# A novel RNA polymerase-sequestering protein upholds stress adaptation in α-proteobacteria

**DOI:** 10.64898/2026.12.18.775190

**Authors:** Chengzhi Yu, Loïc Léger, Yuxiang Zhang, Xiaoxian Wu, Jérôme Coppine, Garance Andri, Mathilde Guzzo, Régis Hallez, Yu Zhang

**Author notes:** These authors contributed equally (Chengzhi Yu, Loïc Léger, Yuxiang Zhang). Correspondence (Y.Z.); (R.H.).

## Abstract

Bacteria respond to environmental stress by remodeling their global gene expression. Here, we report a previously uncharacterized <u>R</u>NAP-<u>s</u>equestering <u>p</u>rotein involved in <u>s</u>tress adaptation (RspS), conserved in the *Alphaproteobacteria* and *Spirochaetes* phyla, which induces global repression of gene transcription under stressful conditions. RspS inactivation in *C. crescentus* cells results in slower growth and impaired stress tolerance. We further determined the cryo-EM structure of the RNAP-RspS complex at 3.75 Å. The structures show that the N-terminal domain of RspS anchors on the RNAP-lobe domain, the C-terminal helix inserts into the RNA exit channel, and the middle disordered negatively charged linker loop likely occupies the DNA main cleft, suggesting that RspS competes with DNA and σ factors to bind RNAP. We further revealed that RspS inhibits formation of the RNAP holoenzyme during transcription initiation and promotes release of DNA and RNA during transcription termination. Collectively, our findings uncover a novel RNAP-sequestering factor and its role in repressing global gene expression upon stress.

## INTRODUCTION

Bacteria inhabit fluctuating environments and adapt to nutrient limitation, oxidative stress, temperature changes, and antibiotic exposure^1–3^. A central feature of this adaptation is the rapid remodeling of gene expression. Under stress, bacteria often reduce the transcription of growth-associated genes while selectively maintaining or activating transcriptional programs that support survival^4^. This redistribution of transcriptional output is achieved through multiple factors in different bacteria, including alternative σ factors, transcription factors, regulatory RNAs, and nucleotide alarmones^5–8^, which adjust the promoter-specific occupancy or transcriptional activity of the RNA polymerase (RNAP).

The stress-induced regulation of transcription at the initiation stage has been studied extensively in *Escherichia coli*. For example, 6S RNA, an approximately 200-nt non-coding RNA, mimics promoter DNA and binds the RNAP-σ^70^ holoenzyme. As a consequence, the 6S RNA-bound RNAP-σ^70^ holoenzyme loses the ability to bind promoters, leading to repression of σ^70^-dependent transcription and shifting the transcription programs towards RNAP-σ^S^ holoenzyme^7,9^. In addition to 6S RNA, Crl further promotes transcriptional reprogramming by facilitating the association of σ^S^ with the RNAP core enzyme and promoter unwinding by the RNAP-σ^S^ holoenzyme^10–13^. Under nutrient limitation and more severe stress conditions, the alarmone (p)ppGpp, together with DksA, modulates RNAP to repress transcription from σ^70^-dependent highly active promoters, like the ribosomal rRNA promoter, and promote transcription of genes driven by alternative σ factors^8^ ^14–16^. These reported mechanisms illustrate that bacteria can adapt to stress by redirecting, inhibiting, or sequestering RNAP to reduce global transcription while preserving stress-adaptive gene expression. Notably, these RNAP regulators display distinct phylogenetic distributions. 6S RNA is widely distributed in different bacterial phyla; DksA and Crl are mainly present in *Gammaproteobacteria*^17^.

Recent reports suggest that the RNAP recycling factor HelD in certain Gram-positive bacteria can also function as a stress-responsive transcriptional regulator. HelD binds RNAP and promotes dissociation of DNA and RNA after transcription termination. Under nutrient-limiting conditions, HelD remains associated with RNAP core enzyme by occupying the main cleft and the secondary channel of RNAP^18–20^. Such interaction prevents RNAP from associating with the σ factors to form an initiation-competent RNAP holoenzyme, thereby leading to RNAP hibernation. The inhibition is relieved by an increased concentration of ATP, the hydrolysis of which by HelD induces its conformational change and dislodges it from RNAP^18,21,22^. The RNAP-δ subunit in *Bacillus subtilis* synergizes with HelD to dissociate RNAP from genomic DNA after transcription termination^22–24^. The knockout mutant of *helD* prolongs bacterial lag phases and causes stress intolerance^22,25–31^, further suggesting a role in stress response. HelD is a clade-specific protein present primarily in *Firmicutes,* with limited distribution in *Actinobacteria*, *Deltaproteobacteria*, and *Deinococcus-Thermus*.

Here, we report a stress adaptation factor, RspS, conserved in *Alphaproteobacteria* and *Spirochaetes*, that functions as an RNAP-sequestering protein. Inactivation of *rspS* in *Caulobacter crescentus* results in mild defects under unstressed conditions but in a severe decrease in cell viability in stressful conditions. RNA-seq analysis suggests that RspS globally represses gene transcription in the stationary phase of growth. The cryo-EM structure of the RNAP-RspS complex, determined at 3.75 Å resolution, revealed that the N-terminal RspS-LID domain anchors the RNAP-lobe domain, the highly negatively charged middle linker region likely occupies the DNA main cleft, and the C-terminal RspS-EFD helix inserts into the RNA exit channel. Structure-guided biochemical assays showed that RspS dissociates RNAP from DNA templates after transcription termination and inhibits transcription initiation. Collectively, our findings report a novel RNAP-associated factor and suggest that RspS is a new stress-responsive RNAP-sequestering factor.

## RESULTS

### RspS is an RNAP-associating protein

RspS was inadvertently identified as an RNAP-associated protein during the purification of endogenous RNAP from *C. crescentus*. The purification of *C. crescentus* RNA polymerase consistently yields three peaks on anion exchange chromatography. The first two peaks correspond to the RNAP core enzyme and the RNAP-σ^70^ holoenzyme, respectively (Extended Data Fig. 1a), while the third peak matches with the five RNAP subunits (2α, β, β’, and ω), less amount of σ^70^ compared with the RNAP-σ^70^ holoenzyme, and an unknown protein of a molecular weight of approximately 25 kDa. The mass spectrometry result of the unknown protein pointed to an uncharacterized protein (Gene ID: CCNA_03705; UniProtKB ID: A0A0H3CDT2) belonging to a protein family of unknown function (Phylogenetic Pfam ID: PF09538; Pfam name: FYDLN_acid (Extended Table 1)).

To validate the interaction between the unknown A0A0H3CDT2 protein and RNAP, we cloned the gene and purified the recombinant protein from *E. coli* cells. The A0A0H3CDT2 protein migrates on SDS-PAGE with an apparent molecular weight of ∼25 kDa, consistent with the observed size of the unknown band, larger than its calculated molecular weight of 17 kDa. As expected, the recombinant A0A0H3CDT2 protein pulled down RNAP in both Strep-tag affinity and size-exclusion chromatography assays (Fig. 1a, b). The binding affinity of the recombinant A0A0H3CDT2 protein towards the RNAP core enzyme is 25 nM, suggesting a tight interaction (Fig. 1c). Based on its functional role (described in the following sections), we designate this new RNAP-associating protein as <u>R</u>NA polymerase <u>s</u>equestering <u>p</u>rotein involved in <u>s</u>tress adaptation (RspS). Phylogenetic analysis indicated that RspS homologs are found exclusively in *Alphaproteobacteria* and *Spirochaetes* (Fig. 1d and Extended Data Figs. 1b, 2).

**Fig 1.**
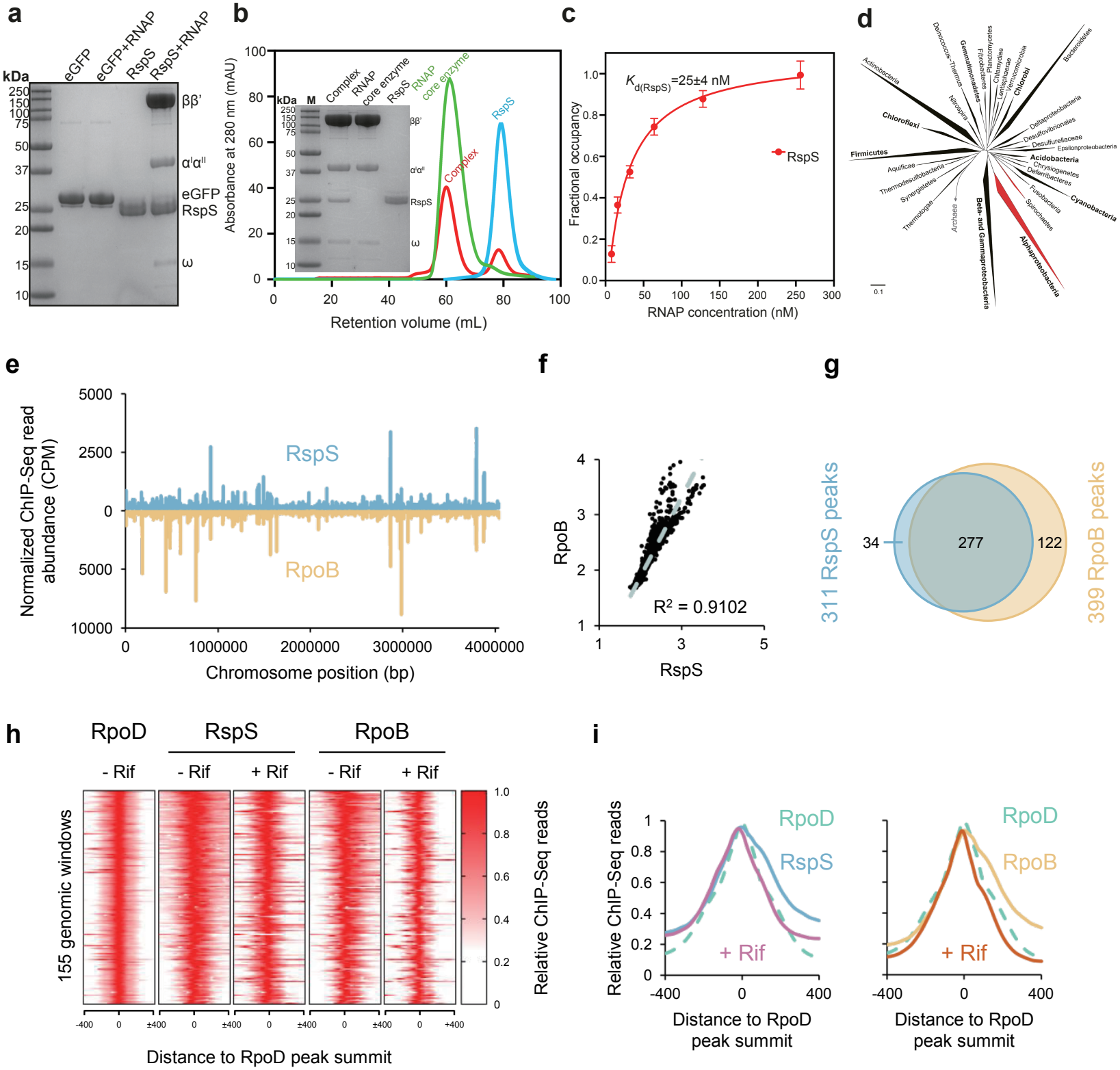
The discovery of RspS as an RNAP-associated protein. **a,** Strep-tagged RspS pulls down RNAP *in vitro* in a Strep-pulldown assay. The Strep-tagged eGFP protein was used as a negative control. The recombinant Strep-tagged eGFP, Strep-tagged RspS, and His_10_-tagged RNAP were over-expressed in *E. coli*, and the purified proteins were used for the pulldown assay. The SDS-PAGE was stained with Coomassie Brilliant Blue. **b,** RspS forms a stable complex with RNAP core enzyme, detected by size-exclusion chromatography on a Hiload Superdex 200 column. **c,** The binding affinity between RspS and the RNAP core enzyme was measured using a fluorescence polarization assay with 8 nM Fluorescein-labeled RspS and indicated concentrations of RNAP. **d,** RspS is present in the phyla *Alphaproteobacteria* and *Spirochaetes*. The phylogenetic tree is adapted from ^32^. **e,** Genome-wide ChIP-Seq occupancy profiles of RspS (top) and RpoB (bottom) in NA1000 *rspS*-Twin-Strep cells grown in PYE medium. ChIP-Seq signals are shown as normalized read abundance in counts per million (CPM). The genome was divided into 500 bp bins, and for each bin, the overlapping number of reads was reported as a function of the total number of mapped reads (in millions). **f,** Correlation between RspS and RpoB ChIP-Seq signals per 500-bp genomic bin. Each point represents one genomic bin. **g,** Overlap between significant RspS and RpoB ChIP-Seq peaks (fold enrichment > 2). **h,** Heatmaps of RpoD, RspS and RpoB ChIP-Seq signals centered on RpoD peak summits (± 400 bp). Profiles are shown for NA1000 *rspS*-Twin-Strep cells untreated (- Rif) or treated with rifampicin (+ Rif). Rows correspond to the 155 genomic regions where RpoD, RspS, and RpoB peaks overlap and are ordered according to decreasing RspS mean signal in untreated cells. ChIP-Seq reads were normalized to the maximum signal within each genomic window. Color intensity indicates normalized read enrichment in 10-bp bins. **i,** Average ChIP-Seq coverage profiles of RpoD (dashed green), RspS (blue), RspS + Rif (purple), RpoB (yellow) and RpoB + Rif (orange) across the 155 genomic regions shown in i.

To analyze the genome-wide occupancy of RspS, we performed ChIP-Seq experiments on a WT strain expressing a Twin-Strep fusion of RspS at the native *rspS* locus (NA1000 *rspS-Twin-Strep*). Chromatin extracted from exponentially growing cells was used to pull down RspS, RNAP (RpoB, β subunit), and the housekeeping σ factor (RpoD, σ^70^). ChIP-Seq profiles revealed that RspS, RpoB and RpoD have a broad genome occupancy (Fig. 1e, Extended Data Fig. 1c) but the genomic distribution of RspS was closer to the RpoB one than the RpoD one. Indeed, RspS occupancy strongly correlated with RpoB occupancy (R² = 0.9102) whereas its correlation with RpoD was substantially weaker (R² = 0.5266) (Fig. 1f and Extended Data Fig. 1d). In support of that, 69% (277/399) of the peaks identified for RpoB (log_2_ fold enrichment > 2) overlapped with 89% (277/311) of RspS peaks, whereas only 27% of RpoD peaks (221/815) overlapped RspS peaks (Fig. 1g and Extended Data Fig. 1e).

Comparison of occupancy profiles centered on RpoD peak summits further highlighted the close relationship between RspS and RNAP. Whereas RpoD exhibited narrow peaks, both RspS and RpoB displayed broader occupancy profiles that extended downstream (Fig. 1h, i). This relationship was also apparent at individual loci, including the ribosomal protein operon where the RspS occupancy profile closely mirrored the RpoB one (Extended Data Fig. 1f). If RspS indeed associates with engaged RNAP during transcription elongation, the inhibition of transcription initiation should alter its occupancy profile. To test this possibility, exponentially growing cells were briefly treated with rifampicin prior to ChIP-Seq analysis. As expected, rifampicin abolished the downstream peak occupancy of RpoB as well as the one of RspS, resulting in narrow peak profiles that closely resembled that of RpoD (Fig. 1h, i and Extended Data Fig. 1f). Together, these findings demonstrate that RspS interacts and co-localizes with RNAP throughout the genome *in vivo*, thereby identifying RspS as a novel RNAP-associated factor.

### RspS anchors the RNAP-lobe domain and occupies the RNAP exit channel

To understand the structural basis of the association between RspS and RNAP, we determined a cryo-EM structure of full-length RspS and RNAP core enzyme at a resolution of 3.75Å (Fig. 2a, b; Extended Data Fig. 4 and Extended Table 2). The cryo-EM map reveals clear density for all subunits of the RNAP core enzyme and strong extra densities around the RNAP-lobe domain and in the RNA exit channel (Fig. 2c, d), suggesting that the different RspS domains bind to distinct locations on RNAP.

**Fig. 2.**
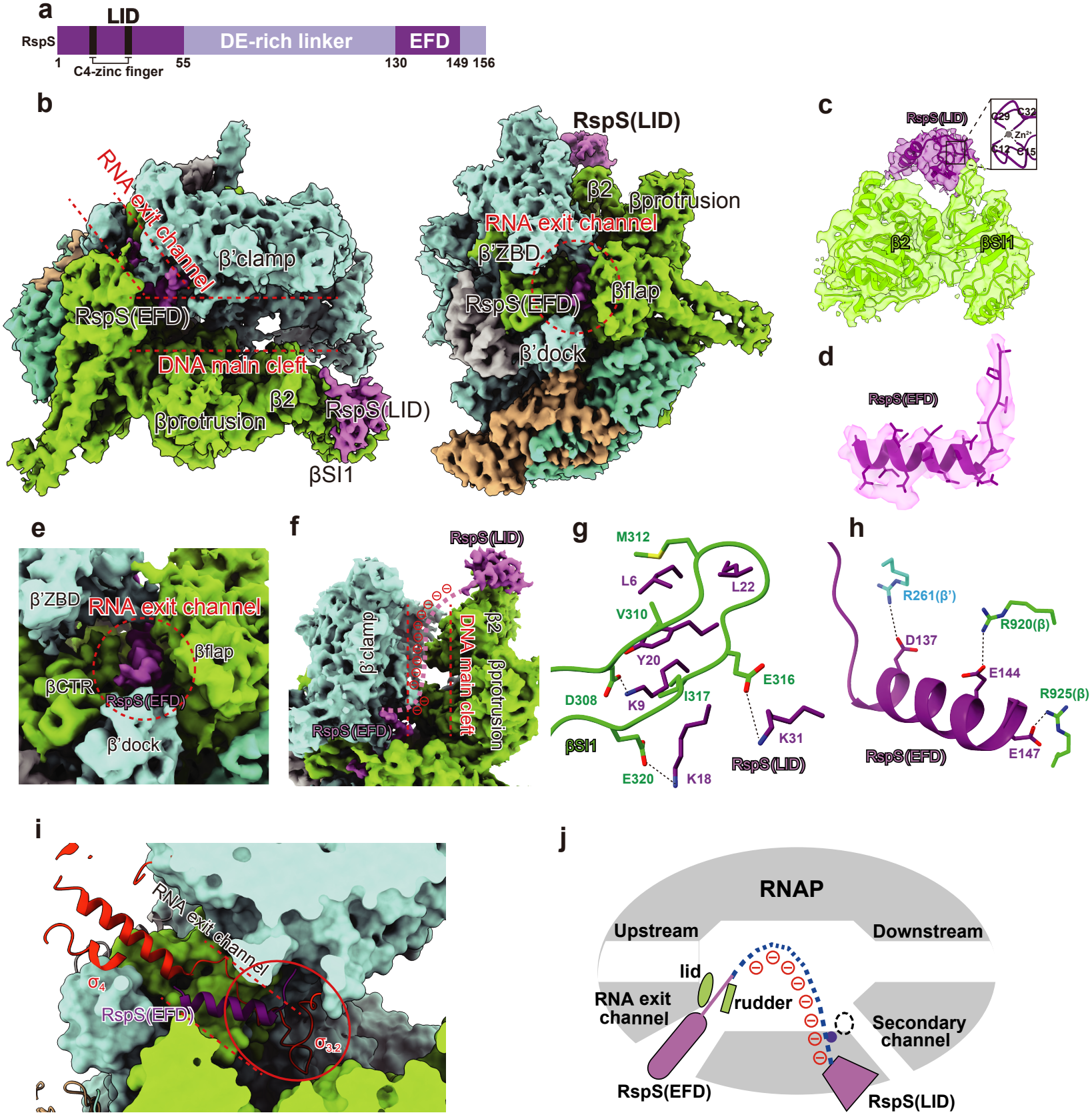
The cryo-EM structure of the RspS-RNAP complex. **a,** The schematic presentation of RspS domains. **b,** The cryo-EM map of the RspS-RNAP complex. **c,** The local cryo-EM map and the structural model of the RNAP lobe domain and RspS-LID domain. The insert shows the zinc finger motif of RspS. **d,** The local cryo-EM map of RspS-EFD. **e,** RspS-EFD helix occupies the RNA exit channel. **f,** The top view orientation of RspS-RNAP indicates the D/E-rich loop(dashed line) of RspS located in the main cleft channel. **g,** The detailed interactions between RspS-LID (purple surface and cartoon) and RNAP-lobe (green cartoon). **h,** The detailed interactions between RspS-EFD (purple surface and cartoon) and residues in the RNAP exit channel (green stick, RNAP-β residues; cyan sticks, RNAP-β’ residues). **i,** The RspS-EFD domain blocks interactions between RNAP core enzyme and the σ_3.2_ domain of σ^70^ factor. Red, σ_3.2_ domain of σ^70^ factor is from *Cc*RNAP-σ^70^ RPo (PDB: 7YE1) is superimposed onto the cryo-EM structure of RNAP-RspS. **j,** Schematic model of the RNAP core enzyme-RspS complex.

Yeast two-hybrid assays confirmed that RNAP uses its lobe domain to interact with RspS and further suggest the N-terminal domain of RspS (designated as RNAP <u>L</u>obe-Interacting <u>D</u>omain; LID) is responsible for the interaction (Fig. 2a and Extended Data Fig. 3a-d). To better model RspS within the cryo-EM density, we subsequently determined the crystal structure of the binary complex of RNAP-lobe (residues 156-461) and RspS (residues 1-53) at 2.2 Å resolution (Extended Data Fig. 5a and Extended Table 3). The N-terminal domain of RspS was perfectly fitted into the cryo-EM map of the RspS-RNAP complex by superimposing the RNAP-lobe domains of the RNAP-RspS cryo-EM structure and the RspS(LID)-βlobe crystal structure (Fig. 2c). On the other hand, the AlphaFold2-predicted C-terminal segment (residues 130-149) could be nicely fitted into the cryo-EM map in the RNA exit channel (Fig. 2d, e). We thereby designated this segment as the RNAP <u>E</u>xit channel-<u>F</u>illing <u>D</u>omain (RspS-EFD) (Fig. 2a, e). Although the approximately 80-residue <u>L</u>inker <u>R</u>egion (LR) is disordered in our cryo-EM map, the highly negatively charged segment is anticipated to be accommodated in the DNA main cleft (Fig. 2f). In summary, our structure reveals that the N-terminal RspS-LID domain binds to the RNAP-lobe domain, the C-terminal RspS-EFD inserts into the RNA exit channel of RNAP, and the middle linker likely occupies the DNA cleft.

The structure provides detailed insights into the interaction between the RNAP-β lobe and RspS-LID. The RspS-LID folds into a β-barrel composed of four antiparallel β-strands that is stabilized by a C4-type zinc finger (Fig. 2c and Extended Data Fig. 5a). The zinc finger does not participate in the interaction with RNAP, but disruption of the zinc finger (C12A, C15A, C29A, and C32A) abolished its interaction with RNAP-β lobe, suggesting the zinc finger likely stabilizes the local folding of the RspS-LID domain (Fig. 2c and Extended Data Fig. 5e). The RspS-LID domain occupies the shallow V-shaped cleft of the RNAP-lobe domain formed between the conserved RNAP-β2 domain and the lineage-specific βSI1 insertion (also known as RNAP-βi4). RspS-LID uses interface I to establish contacts with the βSI1 domain and interface II to interact with the β2 domain (Fig. 2g and Extended Data Fig. 5b, c). In interface I1, an extended loop (residues 308–320) of RNAP-βSI1 occupies a hydrophobic patch on RspS-LID. Specifically, residues V310, M312, G315, and I317 of RNAP-βSI1, along with L6, Y20, and L22 of RspS-LID, contribute to the hydrophobic interactions (Extended Data Fig. 5b, yellow lines in Extended Data Fig. 5d). Moreover, D308, E316, E320 of RNAP-βSI1 form salt-bridge interactions with K9, K18, and K31 of RspS-LID, respectively (Extended Data Fig. 5b, blue lines in Extended Data Fig. 5d). The interface I2 is stabilized by van der Waals interactions between residues A365, I366, and D369 of RNAP-β2 and residues K9, I11, and K18 of RspS-LID (Extended Data Fig 5c, dashed lines in Extended Data Fig. 5d). Alanine substitutions (K9A, K31A, Y20A, D21A, or L22A of RspS; D308A, V310A, E316A, I317A, or E320A of RNAP-lobe domain), bulky mutations (G315R or A365R of RNAP-lobe domain), or charge-reversal mutations (K9E, K18E, or K31E of RspS) substantially impaired the interactions (Extended Data Fig. 5e, f). The results suggest that the RNAP-lobe interacts with RspS-LID through both hydrophobic and charge interactions.

To determine whether RspS associates with genomic DNA through its interaction with RNAP, we generated a strain expressing RspS^K9E^ – one of the interaction-defective mutants described above (Extended Data Fig. 5f) – in fusion with the Twin-Strep tag (NA1000 *rspS^K9E^-Twin-Strep*) and analyzed its genome-wide occupancy by ChIP-Seq. Importantly, in agreement with the two-hybrid assays showing the loss of interaction between RspS^K9E^ and RpoB (Extended Data Fig. 5f), affinity purification assays confirmed that the RspS^K9E^ variant was produced but no longer interacted with the RNAP (Extended Data Fig. 6a). In contrast to RspS, which displayed widespread DNA association, RspS^K9E^ exhibited only background-level ChIP-Seq signal across the chromosome (Extended Data Fig. 6b). Consistent with this observation, genome-wide occupancy of RspS^K9E^ showed little correlation with that of WT RspS (R^2^ = 0.1549; Extended Data Fig. 6c). Moreover, no significant peaks were detected for RspS^K9E^ in contrast to WT RspS, whereas RpoD peaks were identified in both strains (Extended Data Fig. 6d and Extended Data Table 4) and showed a strong correlation (R^2^ = 0.8285; Extended Data Fig. 6d-f). These results show that disruption of the RspS–RNAP interaction abolishes RspS association with DNA.

The structure also provides detailed insights into the interaction between the RNA exit channel and RspS-EFD. RspS-EFD is a short α helix that extends from the DNA main cleft into the RNA exit channel (Fig. 2a, e, f, i). It uses its negatively-charged surface residues (D137, E144, E147) to mimic the electrostatic properties of RNA and engages in extensive charge-charge interactions with positively charged residues within the RNA exit channel (R920 and R925 of the β subunit and R261 of the β’ subunit; Fig. 2h). Structural superimposition of *C. crescentus* RspS-RNAP with *C. crescentus* RNAP-σ^70^ holoenzyme shows that RspS-EFD overlaps with the σ_3.2_ domain of σ^70^, suggesting mutually exclusive binding of RspS-EFD and σ^70^_3.2_ domain to the RNAP core enzyme (Fig. 2i).

The linker region connecting the RspS-LID and RspS-EFD domains is highly negatively charged (36 Asp/Glu residues out of 76). The feature is conserved in RspS proteins of other bacteria (Extended Data Fig. 2). The linker connects the N-terminal RspS-LID and the C-terminal RspS-EFD domains, which are located at the top and bottom of the main cleft (Fig. 2e), respectively. We infer that the negatively charged linker region of RspS occupies the positively charged DNA main cleft, which is expected to interfere with the DNA and RNA binding of the RNAP core enzyme. Overall, our structural data strongly suggest that RspS works as an RNAP sequestering factor.

### RspS is a potential stress-induced RNAP sequestering factor

To investigate the physiological role of RspS, we constructed a Δ*rspS* knock-out (KO) mutant and compared its growth with that of the WT strain. The Δ*rspS* mutant formed smaller colonies and exhibited a slight growth delay in complex PYE medium (Fig. 3a, b). Expression of *rspS* from its native promoter fully complemented this growth defect (Fig. 3a, b), showing that the phenotype results from loss of RspS. To determine whether loss of RspS causes transcriptional defects, we first compared the transcriptomes of exponentially growing WT and Δ*rspS* cells by RNA-Seq. Despite a slight growth defect in these unstressed conditions (Fig. 3a, b), no major changes in gene expression were detected during exponential growth (Fig. 3c and Extended Data Table 4).

**Fig. 3.**
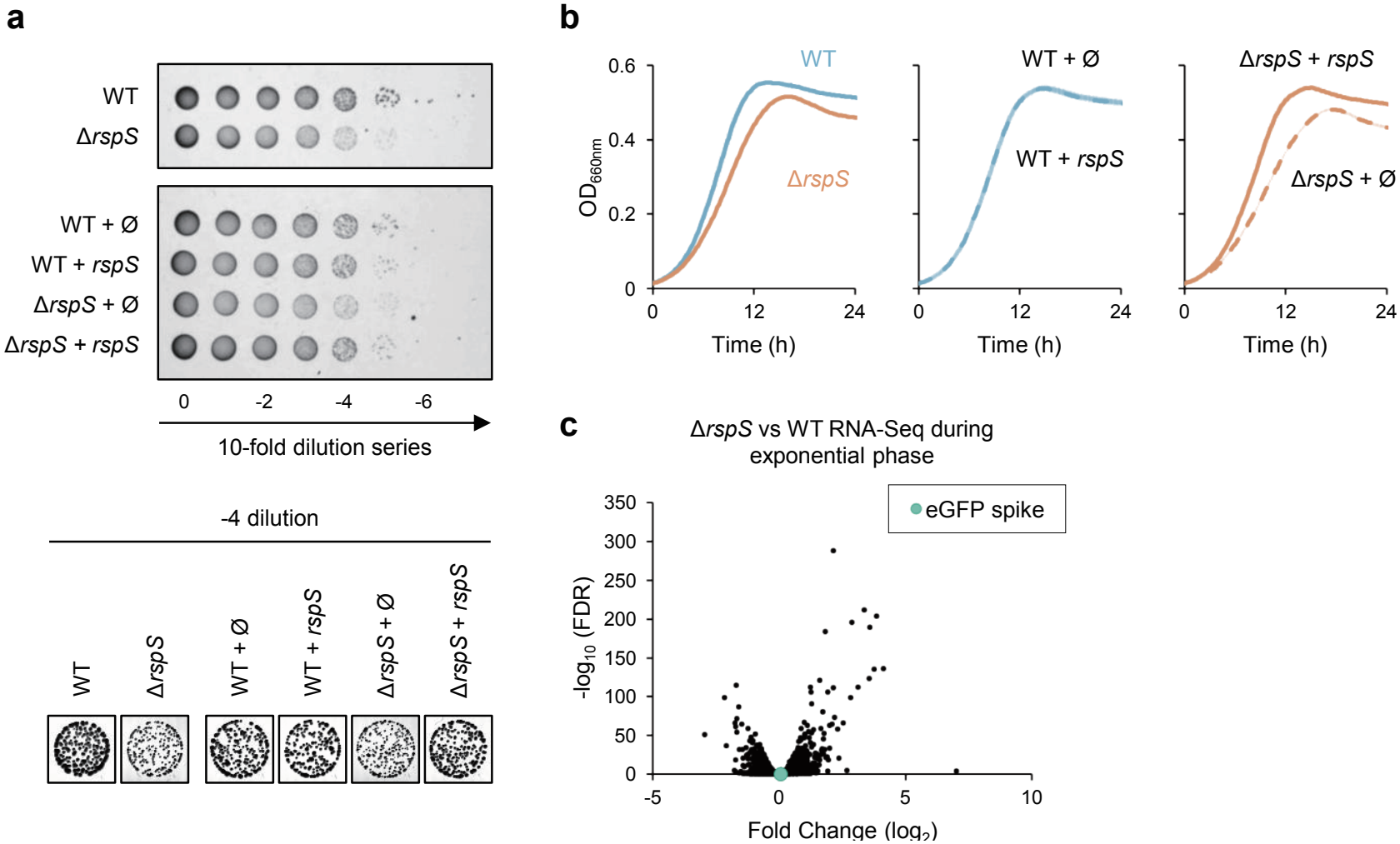
Deletion of *rspS* leads to a slight growth defect without broadly affecting gene expression during exponential phase. **a,** Serial dilution spot assays of the WT strain and the Δ*rspS* mutant either without plasmid or carrying an empty plasmid (pMR10-Ø), or a plasmid expressing *rspS* from its own promoter (pMR10-P*_rspS_*-*rspS*) on PYE agar plates. Enlarged views of the 10^-4^ dilution spots are shown below. **b,** Growth curves of the WT strain and Δ*rspS* mutant either without plasmid or carrying pMR10-Ø, or pMR10-P*_rspS_*-*rspS* in PYE medium. **c,** Volcano plot showing differential gene expression during exponentially growing Δ*rspS* cells relative to the WT strain grown in PYE medium.

Since the impact of RspS is very limited in optimal growth conditions, we hypothesized that RspS function might be activated upon stress. To test this hypothesis, we first compared the growth of the WT and the Δ*rspS* mutant strains in the presence of translation inhibitors. The Δ*rspS* mutant displayed increased sensitivity to kanamycin and, to a lesser extent, to chloramphenicol (Fig. 4a, b). We also compared the bacterial growth of *rspS* mutants in the presence of the transcription inhibitor rifampicin (PYE + Rif; Extended Data Fig. 7a, b). Interestingly, both the KO (Δ*rspS*) and the interaction-defective (*rspS^K9E^*) mutants were more susceptible to rifampicin than the WT cells (Extended Data Fig. 7a, b). The above results suggest that RspS is important for bacterial growth under antibiotic stress. To test whether RspS also plays roles in other stress conditions, we compared the survival of the WT and Δ*rspS* mutant strains in stationary phase. Strikingly, the viability of the Δ*rspS* mutant markedly declined during prolonged incubation in stationary phase, whereas expression of *rspS* from its native promoter restored the survival of Δ*rspS* without impacting the growth or viability in an otherwise WT background (Fig. 4c). Together, these observations strongly suggest that RspS plays an important role in bacterial survival under stressful conditions.

**Fig. 4.**
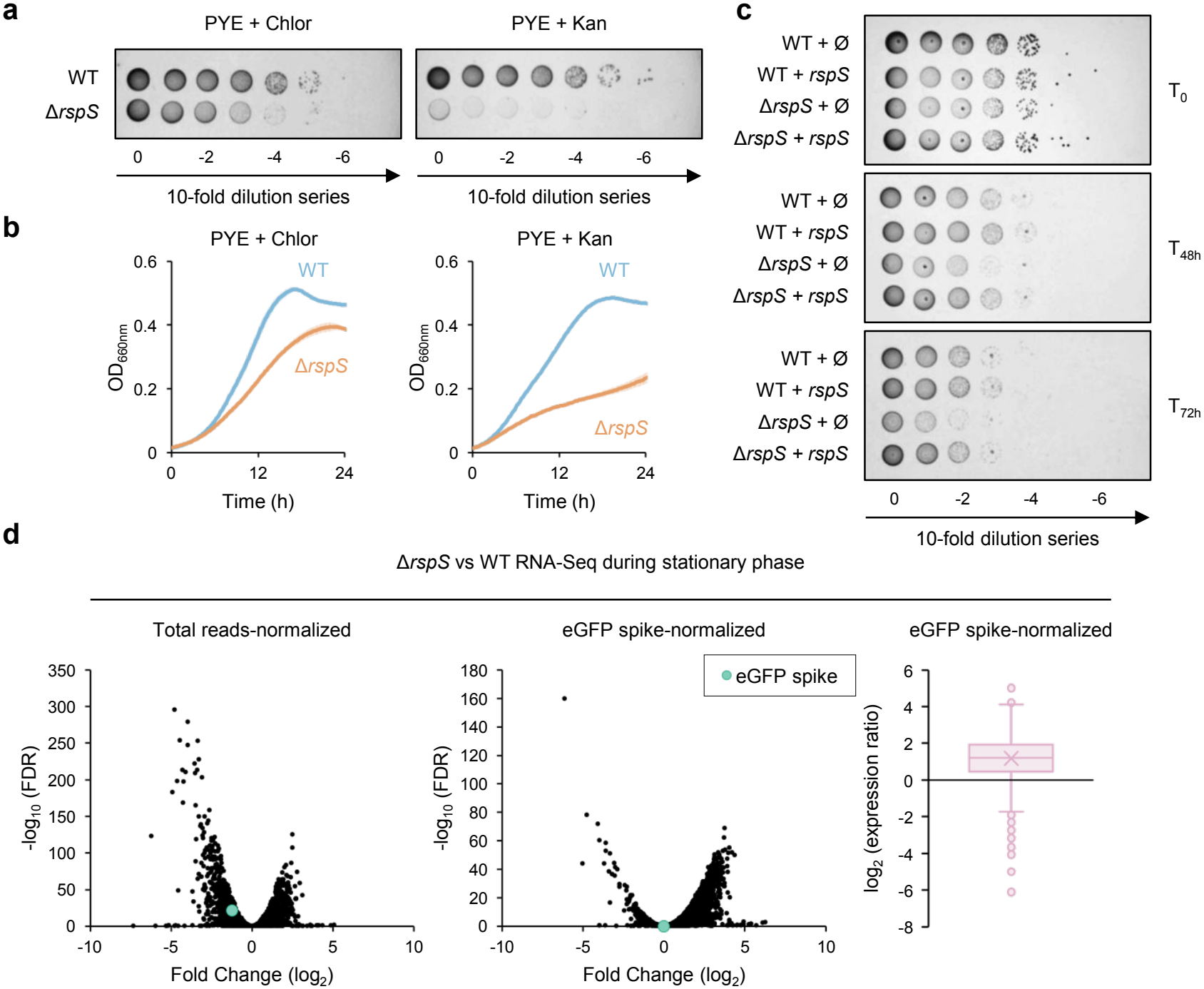
RspS is a potential stress-induced RNAP sequestering factor. **a,** Serial dilution spot assays of the WT strain and the Δ*rspS* mutant grown on PYE agar plates in the presence of chloramphenicol (Chlor; 0.125 μg/mL) or kanamycin (Kan; 0.5 mg/mL). **b,** Growth curves of the WT strain and the Δ*rspS* mutant grown in PYE medium in the presence of chloramphenicol (Chlor; 0.125 μg/mL; left) or kanamycin (Kan; 0.125 μg/mL; right). **c,** Viability assays of the WT strain and the Δ*rspS* mutant either without a plasmid or carrying an empty plasmid (pMR10-Ø), or a plasmid expressing *rspS* from its own promoter (pMR10-P*_rspS_*-*rspS*). Cultures were incubated in PYE medium at 30°C for 72 hours, and samples collected after 0, 48, and 72 hours were serially diluted and spotted onto PYE agar plates. **d,** Transcriptomic comparison of stationary-phase Δ*rspS* and WT cells. The volcano plot on the left shows differential gene expression following standard DESeq2 normalization. The volcano plot in the center shows differential gene expression after normalization to eGFP mRNA spike-in. The box plot on the right shows the distribution of transcript abundance in Δ*rspS* cells relative to WT cells after eGFP spike-in normalization.

Then, we compared the transcriptomes of WT and Δ*rspS* cells at the onset of stationary phase to determine the potential impact of RspS on transcription when reaching this stressful phase. Standard DESeq2 normalization, which assumes similar total RNA abundance between samples, only detected a few differences in gene expression (Fig. 4d, left and Extended Data Table 4). In contrast, normalization using an exogenous mRNA spike-in (eGFP) revealed widespread changes in transcript abundance (Fig. 4d, center and Extended Data Table 4). Spike-in-normalized data further showed that overall transcript abundance was globally increased in stationary-phase Δ*rspS* cells compared to WT cells (Fig. 4d, right and Extended Data Table 4). In fact, transcription is globally reduced in both strains upon entry into stationary phase, but the reduction is much less pronounced in Δ*rspS* cells (Extended Data Fig. 8a, b and Extended Data Table 4), suggesting that RspS decreases gene transcription in the stationary phase of bacterial growth. In contrast, we observed that, in the presence of rifampicin, Δ*rspS* shows much reduced gene expression compared with WT (Extended Data Fig. 8c and Extended Data Table 4).

### RspS inhibits the formation of RNAP-σ^70^ holoenzyme

Our structure shows that RspS-EFD fills up the RNA exit channel and predicts that it occludes the σ_3.2_ domain of σ^70^ from interaction with the RNAP core enzyme (Fig. 2i). We hypothesize that RspS inhibits RNAP-σ^70^ holoenzyme formation. To test this hypothesis, we performed a fluorescence polarization assay to evaluate its effect on the affinity between the RNAP core enzyme and σ^70^ (Fig. 5a). The results show that σ^70^ binds to the RNAP core enzyme with a binding affinity of 12.2 nM. Notably, the full-length RspS markedly reduces the affinity, increasing the K_d_ value by ∼ 24-fold to 290 nM. However, the RspS (ΔLR-EFD) has no effect on RNAP holoenzyme formation, consistent with the structural finding that only the RspS-EFD domain exhibits steric hindrance to σ^70^. As the RNA exit channel accommodates R3.2 of all σ^70^-family σ factors ^33–35^, and RII.2-RII.3 of σ^54 36–38^, we expect that RspS likely inhibits the formation of all types of RNAP holoenzymes.

**Fig. 5.**
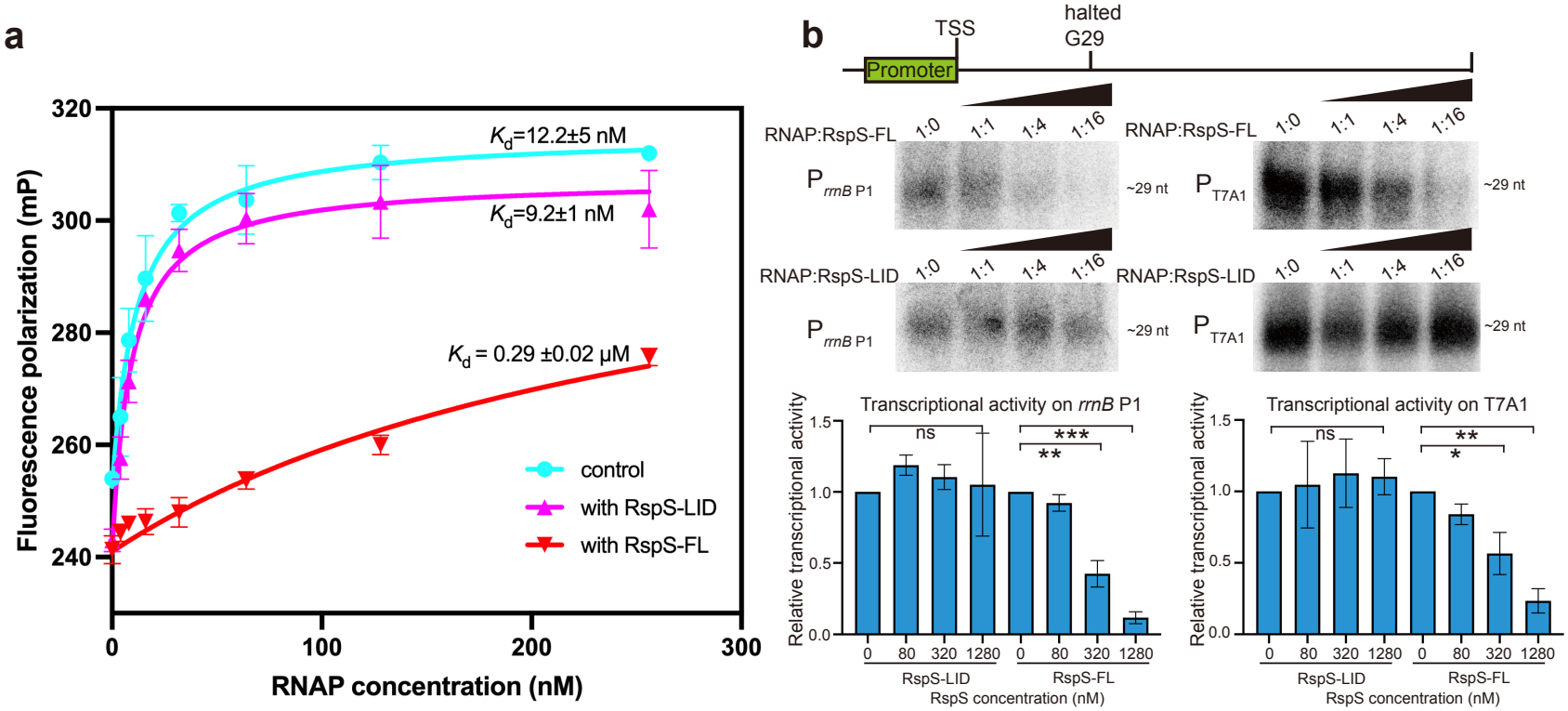
RspS inhibits transcription initiation by preventing RNAP holoenzyme formation. **a,** RspS inhibits the formation of the RNAP-σ^70^ holoenzyme. The 5-tetramethylrhodamine (TMR)-labeled σ^70^ was incubated with indicated concentrations of RNAP core enzyme in the presence or absence of RspS (512 nM) or RspS-LID (512 nM). **b,** RspS inhibits transcription initiation in a single-round *in vitro* transcription assay. The single-round transcription was performed in the presence of increased concentrations of full-length RspS or RspS-LID with a molar ratio of RNAP: RspS from 1:1 to 1:16. Data are presented as mean ± SD (n = 3). Statistical significance for the indicated comparisons was assessed using a two-tailed unpaired Student’s t-test. **P < 0.01, ***P < 0.001.

The impairment of RNAP holoenzyme formation is expected to inhibit gene transcription initiation; to test this hypothesis, we performed a single-round *in vitro* transcription assay using a ribosomal RNA promoter (*rrnB* P1) and a phage promoter (T7A1). The results show that as the concentration of RspS increased, the levels of run-off transcripts from all the tested promoters progressively decreased in a single-round transcription experiment (Fig. 5b), consistent with the RNA-seq results and supporting the conclusion that RspS inhibits transcription initiation. In contrast, the RspS-LID domain alone does not inhibit RNA transcript production, supporting the important role of the RspS-EFD and LR domains for transcription inhibition. In support of this, neither the truncated variants lacking the LR and EFD domains (*rspS*^ΔLR-EFD^) nor the one lacking the LID domain (*rspS^ΔLID^*) did complement the sensitivity of Δ*rspS* cells to chloramphenicol (Extended Data Fig. 7c-d). Altogether, we show that RspS inhibits transcription initiation likely by preventing the formation of the RNAP-σ^70^ holoenzyme.

### RspS promotes post-termination release of DNA and RNA from RNAP

The cryo-EM structure shows that RspS-EFD occupies the RNA exit channel and RspS-LR likely occupies the DNA main cleft. The overlap of RspS with DNA/RNA in the main cleft implicates direct competition between the two and thereby predicts that RspS likely also affects transcription elongation and/or termination. To explore the potential effects of RspS on these transcription stages, we first tested whether RspS competes with RNAP for binding to the elongation or post-termination DNA/RNA scaffolds. Fluorescence polarization experiments demonstrated that RspS significantly reduced the affinity between RNAP and the post-termination DNA bubble scaffold (Fig. 6a)^39^, while only having a modest effect on the nucleic-acid scaffold for transcription elongation (Fig. 6b). Results from *in vitro* transcription elongation and termination assays revealed that RspS had no impact on elongation efficiency or the kinetics of transcription pausing (Fig. 6c), but increased the efficacy of intrinsic termination in multiple-round transcription experiments (Fig. 6d). These results suggest RspS promotes transcription termination.

**Fig. 6.**
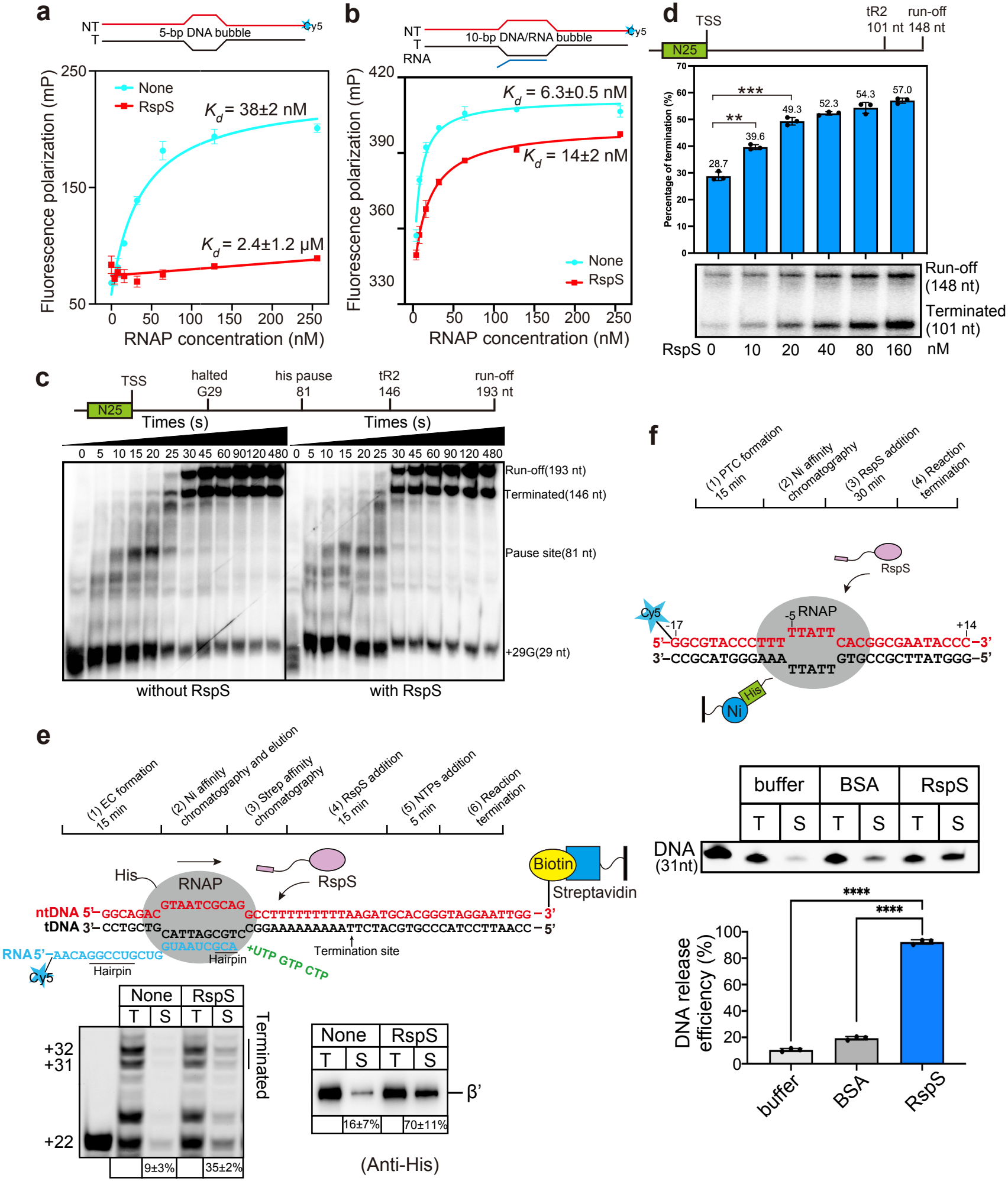
RspS promotes transcription termination. **a,** RspS decreases the binding affinity of RNAP to the post-termination dsDNA scaffold. The Cy5-labeled dsDNA comprising a 5-bp pre-melted bubble is incubated with various concentrations of RNAP core enzyme in the presence or absence of RspS (2 μM). **b,** RspS has no effect on the binding affinity of RNAP to the elongating DNA-RNA scaffold. The Cy5-labeled DNA-RNA scaffold is incubated with various concentrations of RNAP core enzyme in the presence or absence of RspS (2 μM). **c,** RspS has no impact on transcription pausing. The RNA halted at the +29 position is extended in the presence or absence of RspS (640 nM). The transcription pausing in the presence or absence of RspS shows similar kinetics. **d,** RspS increases termination efficiency. The multiple-round transcriptions were performed using a DNA scaffold with an N25 promoter and an intrinsic terminator at the +101 position in the presence of increased concentrations of RspS. **e,** RspS promotes the release of RNA and RNAP from the immobilized DNA template during transcription termination. A transcription elongation complex was reconstituted with RNAP and a pre-annealed DNA-RNA scaffold comprising a biotin-labeled non-template DNA and a Cy5-labeled 22-nt RNA. RNA extension is allowed by the addition of 100 μM NTPs (UTP, GTP, CTP) for 5 minutes. The RNA signal is measured by Cy5 fluorescence, and the RNAP is detected by Western blotting using an anti-His antibody. T, total; S, supernatant. **f,** RspS promotes the release of DNA from the post-termination transcription complex. The post-termination complex that comprises His-tagged RNAP and a 5-bp pre-melted dsDNA (the non-template DNA is Cy5-labeled at its 5’ terminus) is immobilized on Ni-NTA beads. RspS (10 μM) or BSA was challenged to release DNA from the complex. The DNA signal is measured by Cy5 fluorescence. T, total; S, supernatant. Data are presented as mean ± SD (n = 3). Statistical significance for the indicated comparisons was assessed using a two-tailed unpaired Student’s t-test. **P < 0.01, ***P < 0.001, ****P < 0.0001.

The post-termination effect of RspS is likely due to the displacement of DNA/RNA by the LR and EFD domains of RspS. To test this hypothesis, we performed *in vitro* transcription using a bead-immobilized DNA template. First, a transcription elongation complex was reconstituted and immobilized on the Streptavidin beads. RNA extension is allowed by the addition of NTP in the presence or absence of RspS. The results show that RspS substantially increased the release of RNA (35±2% *vs* 9±3%) and RNAP (70±11% *vs* 16±7%) into the supernatant fractions compared with the control (Fig. 6e). Previous reports in the literature showed that RNAP partially retains on genomic DNA after RNA release during termination ^40,41^. Therefore, we tested whether RspS also promotes dissociation of post-termination DNA from RNAP. In this experiment, the post-termination complex comprising RNAP and a dsDNA with 5-bp pre-melted bubble is immobilized on beads, and RspS is subsequently applied to induce DNA release. The results show that ∼92% of DNA is released from the immobilized RNAP by RspS, while the major fraction of DNA is retained on RNAP in the control BSA experiment group (Fig. 6f), supporting the hypothesis. Taken together, these results suggest that RspS facilitates release of DNA and RNA post-termination and thereby promotes dislodgement of RNAP from genomic DNA.

## DISCUSSION

In this work, we identified a novel RNAP-associated factor, RspS, which is important for *C. crescentus* survival under stress conditions. The cryo-EM structure shows RspS anchors RNAP through its N-terminal RspS-LID domain, inserts into the RNA exit channel of RNAP with its C-terminal EFD domain and likely occupies the DNA main cleft with its negatively charged middle linker region. Biochemical assays show that RspS prevents RNAP holoenzyme formation and facilitates RNAP release from genomic DNA after transcription termination. We propose that, under stress conditions, RspS promotes dissociation of the RNAP core enzyme from chromatin and inhibits gene transcription by preventing assembly of competent RNAP holoenzymes. In support of this hypothesis, we observe that upon entry into stationary phase, RspS induces a global reduction of transcription and sustains viability in such stressful conditions. On the contrary, the role played by RspS seems to be more restricted when the growth conditions are favourable, since *rspS* mutants display only a slight growth delay during exponential phase. Despite no major RspS-dependent effect on transcription was detected in these conditions, a general trend can be observed with the expression of genes related to translation. Indeed, most ribosomal and tRNA genes are moderately less expressed (log_2_ fold change > -1) in the Δ*rspS* mutant when compared to the WT (Extended Data Fig. 9a). Thus, a global – though limited – reduction of translational activity might explain the slight growth defect of Δ*rspS* cells during exponential phase. Interestingly, the same ribosomal and tRNA genes are overexpressed in Δ*rspS* mutant during stationary phase (Extended Data Fig. 9b), further supporting that RspS is required during stress (i) to shut down transcription of genes involved in active growth and (ii) to make RNAP available for the transcription of stress-related genes. This also implies that RspS is activated upon stress, but the underlying mechanism is unknown.

To the best of our knowledge, RspS is the first factor reported to regulate RNAP activity by occupying the RNA exit channel. The channel accommodates the σ_3.2_ of σ^70^-type factors and the RII.2-RII.3 domain of σ^54^-type factors; therefore, the interaction of RspS-EFD with RNAP is expected to disrupt the assembly of the RNAP holoenzyme with all types of σ factors, thereby globally decreasing cellular gene transcription activity. However, among the 17 alternative σ factors encoded in *C. crescentus*, several of them might be less sensitive to RspS inhibition to allow the transcription of stress-related genes.

The interaction of RspS-EFD and RspS-LR with RNAP likely contributes to the release of RNA and DNA from RNAP at the transcription termination stage. The insertion of RspS-EFD into the RNA exit channel would displace RNA in the channel. Moreover, the negatively charged RspS-linker would further displace DNA in the DNA main cleft. In our previous work, we have trapped a post-termination intermediate state, in which *E. coli* RNAP remains bound to DNA by maintaining a smaller transcription bubble after RNA release^39^. Such a weak interaction would be more susceptible to displacement by the RspS-linker domain than during transcription elongation, explaining why RspS has no effect on RNAP-DNA/RNA interaction during transcription elongation but promotes their release during transcription termination.

RspS differs from the RNAP recycling factor HelD in structure and model of action. HelD inserts its two extended arms into the primary and secondary channels of RNAP, displacing DNA/RNA from the main cleft. Moreover, HelD induces conformational changes at the RNAP rifampicin-binding site, thereby alleviating rifampicin’s inhibitory effect on transcription^42^. Notably, the RspS-Linker might also interfere with rifampicin binding, explaining its protective effect against rifampicin (Fig. 2e, 2f; Extended Data Fig. 7). Despite these differences, both RspS and HelD inhibit RNAP holoenzyme formation after dislodging DNA and RNA, and globally reduce gene transcription under stress conditions.

Intriguingly, *E. coli* RapA and Mfd also dislodge stalled RNAP from genomic DNA, but their mechanisms and functional consequences differ from those of RspS. RapA binds near the RNA exit channel of RNAP. Upon nucleotide binding and hydrolysis, RapA undergoes large conformational changes that are transmitted to the RNAP-β’ zinc-binding domain (ZBD) and clamp, resulting in clamp opening and release of retained nucleic acids from post-termination RNAP complexes^43^. Mfd acts on backtracked elongation complexes through a different mechanism. It contacts RNAP around the clamp and β-lobe regions^44,45^ and uses ATP-dependent translocation on upstream DNA to push against the stalled elongation complex^45^. In addition, the profound conformational changes of Mfd induce opening of the RNAP clamp and rotation of the β lobe-SI1 domain, further weakening RNAP-DNA interactions and facilitating dissociation of the whole complex^44^. In contrast to RspS and HelD, RapA and Mfd do not inhibit RNAP holoenzyme formation following dissociation of the RNAP-nucleic acid complex, thereby permitting efficient reinitiation of subsequent rounds of transcription.

The known RNAP recycling/sequestering factors are relatively limited in distribution among bacteria. RapA is restricted to *Beta* and *Gammaproteobacteria*. HelD is primarily present in *Actinobacteria*. Our newly identified factor, RspS, is present in *Alphaproteobacteria* and *Spirochaetes*, expanding the known distribution of RNAP recycling factors and suggesting that factors promoting RNAP recycling/sequestering are likely widespread across diverse bacterial species. This raises the possibility that other bacterial clades contain unknown recycling factors.

In summary, we have identified a novel RNAP-sequestering factor that plays a crucial role in bacterial growth and stress adaptation. These findings provide new insights into transcriptional regulation in bacteria.

## MATERIALS AND METHODS

### Bacterial strains, plasmids and synthetic DNA used in this study

Bacterial strains, plasmids and synthetic DNA used in this study are listed in Extended Table 4, Table 5, respectively.

### Plasmid constructions

For protein expression, the RspS (FL) and variant genes were amplified from the *C. crescentus* NA1000 genome and then inserted into the linear pET28a plasmid by a seamless assembly method (*pEASY*-Basic Seamless Cloning and Assembly Kit, Transgen Biotech, Inc). For protein labeling with FAM, the RspS (M1C) mutant was generated by site-directed mutagenesis (Fast Mutagenesis System, Transgen Biotech, Inc). The strep tag was fused to the *rspS* or *gfp* gene fragments and then inserted into the pET28a-TEV plasmid. The DNA fragment of βlobe was cloned into the pET28a-TEV plasmid in the same way as above. For yeast two-hybrid assay, RspS and its variants were amplified and inserted into pGADT7. RNAP subunit genes and *rpoB* variants were cloned into pGBKT7. pARTaq-N25-mangoIII-λt_R2_ was generated by site-directed mutagenesis using pARTaq-N25-λt_R2_ as the template. *C. crescentus rspS^K9E^* was amplified from *rspS^K9E^* synthetic DNA by PCR using oligonucleotides 4903/4904 and cloned into the pNPTS138 vector digested with *Eco*RV to obtain pNPTS138-*rspS^K9E^*. The upstream and downstream regions of *C. crescentus rspS* were amplified from NA1000 gDNA using oligonucleotides 4640/4571 (*Hind* III/*Eco* RI) and 4641/4642 (*Eco* RI/*Bam* HI), respectively, and ligated into the pNPTS138 vector digested with *Hind* III and *Bam* HI to obtain pNPTS138-Δ*rspS*. The P*_rspS_*-*rspS* DNA fragment was amplified from NA1000 gDNA using oligonucleotides 4574/2099 and ligated into the pMR10 vector digested with *Bam* H and *Eco* RI to obtain pMR10-P*_rspS_*-*rspS*. The *C. crescentus* P*_rspS_* fragment and DNA fragment encoding RspS^ΔLID^ amplified from NA1000 gDNA using oligonucleotides 4574/4572 and 4573/2099, respectively, were fused by an overlap PCR, and the PCR product was then ligated into pMR10 vector digested with *Bam* HI and *Eco* RI to obtain pMR10-P*_rspS_*-*rspS^ΔLID^*. The *C. crescentus* P*_rspS_* fragment and DNA fragment encoding RspS^ΔLR-EFD^ were amplified from NA1000 gDNA using oligonucleotides 4574/4575 and ligated into the pMR10 vector digested with *Bam* HI and *Eco* RI to obtain pMR10-P*_rspS_*-*rspS^ΔLR-EFD^*. The 3’ *C. crescentus rspS* was amplified from NA1000 gDNA using oligonucleotides 2098/2363 and ligated into pMCS-1-Twin-Strep_3’ vector digested with *Hind* III and *Eco* RI to obtain pMCS-1-Twin-Strep_3’-*rspS*. The 3’-*rspS* fragment digested from pMCS-1-Twin-Strep_3’-*rspS* (*Kpn* I/*Bam* HI) and the downstream region of *C. crescentus rspS* amplified from NA1000 gDNA using oligonucleotides 2209/2207 (*Hind* III/*Kpn* I) were ligated into the pNPTS138 vector digested with *Hind* III and *Bam* HI to obtain pNPTS138-*rspS-Twin-Strep*.

### Strain constructions

#### NA1000 Δ*rspS*

Triparental mating between NA1000, MT607-pRK600 and Top10-pNPTS138-Δ*rspS* was performed with selection on a PYE plate containing nalidixic acid (Nal) and kanamycin (Kan). Kanamycin-resistant (Kan^R^) colonies were cultivated overnight in PYE and plated onto PYE plates containing 3% sucrose. Sucrose-resistant (Suc^R^) and Kan-sensitive (Kan^S^) colonies were screened by PCR with oligonucleotides 4680/4681.

#### NA1000 *rspS^K9E^*

Triparental mating between NA1000, MT607-pRK600 and Top10-pNPTS138-*rspS^K9E^* was performed with selection on a PYE Nal Kan plate. Kan^R^ colonies were cultivated overnight in PYE and then plated onto PYE plates containing 3% sucrose. Suc^R^ and Kan^S^ colonies were screened by PCR with oligonucleotides 4574/2099.

#### NA1000 *rspS-Twin-Strep*

Triparental mating between NA1000, MT607-pRK600 and Top10-pNPTS138-*rspS-Twin-Strep* was performed with selection on a PYE Nal Kan plate. Kan^R^ colonies were cultivated overnight in PYE and then plated onto PYE plates containing 3% sucrose. Suc^R^ and Kan^S^ colonies were screened by PCR with oligonucleotides 1297/1298.

#### NA1000 *rspS^K9E^*-*Twin-Strep*

Triparental mating between NA1000 *rspS-Twin-Strep*, MT607-pRK600 and Top10-pNPTS138-*rspS^K9E^* was performed with selection on a PYE Nal Kan plate. Kan^R^ colonies were cultivated overnight in PYE and then plated onto PYE plates containing 3% sucrose. Suc^R^ and Kan^S^ colonies were screened by PCR with oligonucleotides 4574/2099.

### Mass spectrometry and analysis

The RspS band was cut from SDS-PAGE gel, destained with 30% ACN/100 mM NH_4_HCO_3_, and dried in a vacuum centrifuge. The in-gel proteins were reduced with dithiothreitol (10 mM DTT/100 mM NH_4_HCO_3_) for 30 min at 56°C, then alkylated with iodoacetamide (200 mM IAA/100 mM NH_4_HCO_3_) in the dark at room temperature for 30 min. Gel pieces were successively rinsed with 100 mM NH_4_HCO_3_ and 100 mM ACN. The extracted protein samples were digested overnight with 12.5 ng/μl trypsin in 25 mM NH_4_HCO_3_. The peptides were extracted thrice with 60% ACN/0.1% TFA. The extracts were pooled and dried by a vacuum centrifuge.

The mass spectrometry experiments were performed on a Q Exactive mass spectrometer coupled to Easy nLC (Thermo Fisher Scientific). The peptide mixture was loaded onto the C18-reversed phase column (15 cm long, 75 μm inner diameter, packed in-house with RP-C18 5 μm resin) in HPLC buffer A (0.1% Formic acid in HPLC-grade water) and separated with a linear gradient of HPLC buffer B (0.1% Formic acid in 84% acetonitrile) at a flow rate of 250 nL/min over 20 min. MS data were acquired using a data-dependent top-10 method, dynamically selecting the most abundant precursor ions from the survey scan (300–1800 m/z) for HCD fragmentation. The target value is determined using predictive Automatic Gain Control (pAGC). Dynamic exclusion duration was 20 s. Survey scans were acquired at a resolution of 70,000 at m/z 200, and the resolution for HCD spectra was set to 17,500 at m/z 200. The normalized collision energy was 27 eV, and the underfill ratio, which specifies the minimum percentage of the target value likely to be reached at maximum fill time, was defined as 0.1%. The instrument was run with peptide recognition mode enabled.

The MS data were analyzed using the MASCOT engine (Matrix Science, London, UK; version 2.2) against UniProt_Caulobacter_63151.fasta (63151 total entries, downloaded on 2017-11-20). For protein identification, the following options were used. Peptide mass tolerance=20 ppm, MS/MS tolerance=0.1 Da, Enzyme=Trypsin, Missed cleavage=2, Fixed modification: Carbamidomethyl (C), Variable modification: Oxidation (M), ion score ≥ 20 at peptide and protein level.

### Protein expression and purification

The pET28a plasmids encoding *rspS* and its derivatives were transformed into BL21(DE3) cells. The cells were grown to an OD_600_ of ∼0.8 at 37°C and induced with 0.1 mM IPTG for 18 h at 18°C. Cells were harvested by centrifugation at 8,000 rpm for 5 min and lysed in buffer A (50 mM Tris-HCl, pH 7.7, 500 mM NaCl, 5% glycerol, 5 mM β-mercaptoethanol, 1×Protease Inhibitor Cocktail (APExBIO, Houston, USA)) at 4°C using an Avestin EmulsiFlex-C5 cell disrupter (Avestin, Inc.). RspS and its derivatives were purified by a Ni-NTA affinity chromatography column (SMART Lifesciences). Subsequently, the proteins were further purified by size-exclusion chromatography on a Superdex 200 Increase column (GE Healthcare, Inc.) in buffer B (10 mM Tris-HCl, pH 7.7, 100 mM NaCl, 1% glycerol, 1 mM DTT). The elution fractions of the proteins were pooled, concentrated, aliquoted, and stored at -80°C. Unless otherwise indicated, all recombinant proteins were purified using the same procedure.

The endogenous or exogenous *C. crescentus* RNAP enzyme was purified essentially as described previously^46,47^. The *C. crescentus* RNAP holoenzyme was reconstituted by incubating RNAP core enzyme and σ^70^ in a molar ratio of 1:3 and separated on a Hiload Superdex 200 column (GE Healthcare) in buffer B. The holoenzyme was then concentrated, aliquoted, and stored at –80°C.

### Strep pull-down assay

The pull-down assays were carried out using His_10_-tagged CcRNAP core enzyme and Strep tag II-tagged CcRspS. Strep tag II-tagged eGFP was used as a negative control. 100 μL Strep-Tactin-agarose beads (SMART Lifesciences) were incubated with strep-tagged eGFP (control) or strep-tagged RspS in binding buffer (10 mM Tris-HCl pH7.7, 100 mM NaCl, 1%(v/v) Glycerol, 1 mM DTT) at 4°C for 1 h and washed 3 times with 1 mL wash buffer (10 mM Tris-HCl pH7.7, 100 mM NaCl, 1%(v/v) Glycerol, 1mM DTT, 0.1% BSA) to remove unbound proteins. The beads were resuspended in 500 µL of binding buffer containing 1 mg CcRNAP core enzyme and 0.1% BSA, then incubated at 4 ℃ for 3 h under rotation. The beads were collected by centrifugation at 850×g at 4°C for 2 min, then washed three times with 1 mL of wash buffer and twice with 1 mL of binding buffer. Finally, the bound proteins were eluted using the binding buffer containing 5 mM D-desthiobiotin (Sigma-Aldrich), and protein interactions were analyzed by SDS-PAGE and Coomassie staining.

### RspS-RNAP complex assembly

The RspS was mixed with RNAP core enzyme or holoenzyme in a 3:1 molar ratio in buffer B at 4°C for 1 h. The mixture was then separated on a size-exclusion chromatographic column, Hiload Superdex 200 (GE Healthcare, Inc.), equilibrated in 10 mM HEPES, pH 7.5, 100 mM KCl, 5 mM MgCl_2_, 2 mM DTT. Fractions containing CcRspS-RNAP complex were collected and concentrated to 19 mg/mL. The RspS(LID)-βlobe complex was incubated in the same way as above and then separated on a size-exclusion chromatography column, HiLoad Superdex 75 (GE Healthcare, Inc). The elution fractions of the complex were pooled, concentrated, aliquoted, and stored at -80°C.

### Protein labeling

RspS (M1C) was labeled with fluorescein-5-maleimide on an exogenous cysteine at the N-terminus. The labeling reaction mixture containing 50 μM RspS and 500 μM fluorescein-5-maleimide (ThermoFisher Scientific, Inc.) was incubated in PBS buffer without any reducing agent at room temperature for 1 h. The reaction was terminated by adding 5 mM DTT, and the reaction mixture was loaded onto a PD-10 desalting column (GE Healthcare, Inc.). The fractions containing labeled protein were pooled and concentrated to 3 mg/mL.The *C. crescentus* σ^70^ was labeled at residue 235 (V235C) with 5-tetramethylrhodamine (TMR). The labeling procedure was the same as above.

### Fluorescence polarization assay

To measure the affinity of RspS (FL) and RNAP core enzyme, the fluorescein-labeled RspS (8 nM) was incubated with RNAP core enzyme (0, 8, 16, 32, 64, 128, and 256 nM). The reaction mixtures were incubated in PBS buffer supplemented with 0.025% Tween-20 and 1 mM DTT in a 96-well plate (Corning, Inc.) at room temperature for 5 min. The fluorescence polarization signals were measured using a plate reader (SPARK, TECAN Inc.; excitation and emission filters of 485/20 and 520/20 nm, respectively. The data were plotted in GraphPad Prism version 9.5.1 (GraphPad Software, Inc.) and the dissociation constant KD was estimated by fitting the data to the following equation, F = B[S]/(KD+[S])+F0, where F is the FP signal at a given concentration of RNAP, F0 is the FP signal in the absence of RNAP, [S] is the concentration of RNAP, and B is an unconstrained constant.

To measure the affinity of RNAP core enzyme and σ^70^ in the presence or absence of RspS, fluorescence polarization assays were performed using TMR-labelled σ^70^ prepared as described above. TMR–σ^70^ was maintained at a final concentration of 4 nM and incubated with increasing concentrations of the RNAP core enzyme in the same binding buffer described above. For the control and RspS-LID conditions, RNAP core enzyme was added at final concentrations of 4, 8, 16, 32, 64, 128, and 256 nM. RspS-LID was included at a fixed concentration of 512 nM. For measurements in the presence of full-length RspS (RspS-FL), RNAP core enzyme was added at final concentrations of 4, 8, 16, 32, 64, 128, 256 nM, and RspS-FL was maintained at 512 nM. After incubation to allow binding equilibrium to be reached, fluorescence polarization was measured and expressed in millipolarization units (mP). The equilibrium dissociation constants (Kd) were determined by nonlinear regression using a one-site binding model. Data are presented as the mean ± s.d. of three independent measurements.

To measure the affinity of RNAP core enzyme and various scaffolds with or without RspS, we used synthesized DNA and RNA oligonucleotides to reconstitute DNA-RNA scaffolds. To reconstruct the scaffolds, Cy5-labeled non-template DNA was incubated with template DNA and RNA at a 1:1.2:1.3 molar ratio in an annealing buffer (20 mM Tris-HCl, pH 8.0, 200 mM NaCl), followed by annealing (95°C for 5 min, then 2°C-step cooling to 10°C). After that, the scaffolds (4 nM) were incubated with RNAP core enzyme (0, 4, 8, 16, 32, 64, 128, and 256 nM) in the absence or presence of RspS (2 μM) in PBS buffer supplemented with 0.025% Tween-20 and 1 mM DTT. The reaction mixtures were transferred to a 96-well plate (Corning, Inc.) and incubated at room temperature for 5 min. The fluorescence polarization signals were measured using a plate reader (SPARK, TECAN Inc.; excitation and emission filters of 635/35 and 665/8 nm, respectively. The data processing and dissociation constants were determined as described above.

### Chromatin preparation for chromatin immunoprecipitation coupled to deep sequencing (ChIP-Seq)

Chromatin was prepared as described in ^48^ Briefly, *C. crescentus* cells were grown in PYE medium to an OD_660nm_ of 0.5-0.6 and treated or not with 30 µg/mL rifampicin for 10 minutes. Cells were then crosslinked with 1% formaldehyde in 10 mM sodium phosphate buffer (pH 7.6) for 10 minutes at room temperature followed by 30 minutes on ice. Crosslinking was stopped by addition of glycine to a final concentration of 125 mM. Cells were washed three times with phosphate-buffered saline (PBS; pH 7.4) at 4°C and collected by centrifugation at 12,500 rpm for 10 minutes at 4°C. Cell pellets were resuspended in 450 µL TES buffer (10 mM Tris-HCl pH 7.5, 1 mM EDTA, 100 mM NaCl) and lysed using Ready-Lyse Lysozyme Solution (Biosearch Technologies) according to the manufacturer’s instructions. After 5 minutes of incubation at room temperature, 20 µL of cOmplete Mini EDTA-free Protease Inhibitor Cocktail (Roche) was added. Following an additional 10 minutes incubation at room temperature, 550 µL of ChIP-buffer (1.1% Triton X-100, 1.2 mM EDTA, 16.7 mM Tris-HCl pH 8.1, 167 mM NaCl) supplemented with protease inhibitors was added. Lysates were sonicated using a Bioruptor Pico (Diagenode) in an ice-water bath for 16 cycles of 30 seconds ON and 1 minute OFF to obtain DNA fragments with an average size of 300-500 bp. Sonicated lysates were cleared by centrifugation at 12,500 rpm for 10 minutes at 4°C. The supernatants were transferred to new tubes and centrifugated again at 12,500 rpm for 5 minutes at 4°C. The resulting supernatants were transferred to new tubes. Lysates were normalized to a total protein amount of 10 mg and adjusted to a final volume of 1.5 mL with ChIP buffer supplemented with 0.01% SDS and protease inhibitors. Prepared chromatin samples were used in ChIP-Seq with either MagStrep Strep-Tactin XT magnetic beads (IBA Lifesciences) or SureBeads magnetic beads (Bio-Rad).

### ChIP-Seq assays with MagStrep Strep-Tactin XT magnetic beads

For RspS or RspS^K9E^ affinity capture, prepared chromatin samples were incubated overnight at 4°C with 80 μL of pre-washed MagStrep Strep-Tactin XT magnetic beads (IBA Lifesciences). The beads were washed once with low-salt buffer (0.1% SDS, 1% Triton X-100, 2 mM EDTA, 20 mM Tris-HCl pH 8.1, 150 mM NaCl), high-salt buffer (0.1% SDS, 1% Triton X-100, 2 mM EDTA, 20 mM Tris-HCl pH 8.1, 500 mM NaCl) and LiCl buffer (0.25 M LiCl, 1% NP-40, 1% sodium deoxycholate, 1 mM EDTA, 10 mM Tris-HCl pH 8.1), and twice with TE buffer (10 mM Tris-HCl pH 8.1,1 mM EDTA). Bound chromatin was eluted twice with 250 μL Buffer BXT (IBA Lifesciences). The combined eluates (500 µL) were supplemented with NaCl to a final concentration of 250 mM and incubated overnight at 65°C to reverse crosslinks. The samples were then treated with 2 μg proteinase K for 2 hours at 45°C in the presence of 40 mM EDTA and 40 mM Tris-HCl (pH 6.5). DNA was purified using NucleoSpin PCR Clean-up Mini kit (Macherey-Nagel) and eluted twice in 25 μL Elution Buffer NE (Macherey-Nagel). The combined eluates (50 µL) were submitted to Sequalis (IPG Group, Belgium) for deep sequencing.

### ChIP-Seq assays with SureBeads magnetic beads

For RpoB and RpoD immunoprecipitation, prepared chromatin samples were precleared with 50 μL of BSA-saturated SureBeads magnetic beads (Bio-Rad). Two microliters of antibodies were added to the precleared chromatin and incubated overnight at 4°C. RpoB was immunoprecipitated using monoclonal antibodies against the RNA polymerase β subunit (clone 8RB13, BioLegend) while RpoD was immunoprecipitated using an anti-RpoD monoclonal antibody (clone 2G10, BioLegend). Subsequently, 80 µL of BSA-saturated SureBeads magnetic beads were added and samples were incubated for 2 hours at 4°C. The beads were washed once with low-salt buffer (0.1% SDS, 1% Triton X-100, 2 mM EDTA, 20 mM Tris-HCl pH 8.1, 150 mM NaCl), high-salt buffer (0.1% SDS, 1% Triton X-100, 2 mM EDTA, 20 mM Tris-HCl pH 8.1, 500 mM NaCl) and LiCl buffer (0.25 M LiCl, 1% NP-40, 1% sodium deoxycholate, 1 mM EDTA, 10 mM Tris-HCl pH 8.1), and twice with TE buffer (10 mM Tris-HCl pH 8.1,1 mM EDTA). Antibody-bound chromatin was eluted twice with 250 μL freshly prepared elution buffer (1% SDS, 0.1 M NaHCO_3_). The combined eluates (500 µL) were supplemented with NaCl to a final concentration of 300 mM and incubated overnight at 65°C to reverse crosslinks. The samples were then treated with 2 μg proteinase K for 2 hours at 45°C in the presence of 40 mM EDTA and 40 mM Tris-HCl (pH 6.5). DNA was purified using NucleoSpin PCR Clean-up Mini kit (Macherey-Nagel) according to manufacturer’s instructions for SDS-containing samples. DNA was eluted twice in 25 μL Elution Buffer NE (Macherey-Nagel). The combined eluates (50 µL) were submitted to Seqalis (Gosselies, Belgium) for deep sequencing.

### ChIP-Seq analysis

FASTQ reads were aligned to the *C. crescentus* NA1000 reference genome (NC_011916.1) with BWA-MEM through the Galaxy platform (https://usegalaxy.org/). Occupancy profiles were generated with bamCoverage and normalized to counts per million mapped reads (CPM). Coverage was summarized in either 500-bp or 10-bp bins as indicated for each analysis. Peaks were called with MACS2 ^49^using a q-value cutoff of 0.05. Peaks were ranked by fold enrichment, and those with fold enrichment > 2 were retained for downstream analyses. Peak overlaps were identified with bedtools WindowBed using a ± 80-bp window around each peak summit. Heatmaps were generated using computeMatrix and plotted in GraphPad Prism 10. Heatmap signals were displayed over an 800-bp window centered on the RpoD peak summit.

### Yeast two-hybrid assay

We used the GAL4-based yeast two-hybrid system to analyze protein-protein interactions. Yeast cells were made competent according to the Frozen-EZ Yeast Transformation II kit handbook (Zymo Research, T2001). The *rspS* and its variants as prey on the vector pGADT7 were transformed into AH109 cells, and RNAP subunits or *rpoB* derivatives as bait on the vector pGBKT7 were transformed into Y187 cells. The haploid prey colonies of strain AH109 and haploid bait colonies of Y187 cells were mated and kept in YPDA medium for 24 h, and the diploid yeast cells containing both bait and prey vectors were selected on SD (–Leu, –Trp) plates at 30 °C for 48 h. The colonies were inoculated into SD (–Leu, –Trp) medium and cultured at 30 °C for 24 h. The resulting cell suspensions were spotted onto SD (−Leu, −Trp) and SD (−Ade, −His, −Leu, −Trp) plates and incubated at 30 °C for 4-5 days.

### Crystallization and structure determination

The crystallization drops contained 0.5 μL of 15 mg/mL RspS(LID)-βlobe complex, and 0.5 μL reservoir solution A (20% w/v Polyethylene 8,000, 100 mM HEPES, pH 7.5, and 200 mM Ammonium sulfate) were equilibrated with 100 μL reservoir solution A in a sitting-drop vapor diffusion setup at 22°C for 5 days. The stick crystals were transferred into reservoir solution A containing 15% glycerol and flash-frozen in liquid nitrogen. The diffraction data were collected at Shanghai Synchrotron Radiation Facility (SSRF) beamline BL02U1, and processed using HKL2000^50^. The 3D structure was solved by molecular replacement with Phaser using the structure of *E. coli* UvrD-βlobe complex^51^ (PDB: 7EGS) as the search model. The initial structure was built and adjusted manually in Coot^52^. The final structure of RspS(LID)-βlobe was obtained using several iterative refinements by PHENIX^53^ and Coot. The final model of RspS(LID)-βlobe was refined to R_work_ and R_free_ values of 0.192 and 0.250, respectively. The crystallographic data collection and refinement statistics are summarized in Extended Table 3.

### Pull-down experiments

RspS-Twin-Strep and RspS^K9E^-Twin-Strep pull-down experiments were performed using Strep-Tactin XT gravity-flow columns (IBA Lifesciences). Briefly, NA1000, NA1000 *rspS-Twin-Strep* and NA1000 *rspS^K9E^-Twin-Strep* strains were grown in 200 mL PYE medium to an OD_660nm_ of 0.8. Cells were harvested by centrifugation at 6,000 rpm for 20 minutes at 4°C. Cell pellets were washed three times with 45 mL PBS at 4°C and collected by centrifugation at 6,500 rpm for 15 minutes at 4°C. Cell pellets were resuspended in 2 mL NP-40 lysis buffer containing CelLytic B Cell Lysis Reagent (Sigma-Aldrich), 10 mM MgCl_2_, NP-40 Cell Lysis Buffer (Invitrogen), 12,500 U of Ready-Lyse Lysozyme Solution (Biosearch Technologies), 50 U of DNase I, and protease inhibitors (Roche). Cells were lysed for 30 minutes at room temperature. Lysates were sonicated using a Bioruptor Pico (Diagenode) in an ice-water bath for 5 cycles of 10 seconds ON and 1 minute OFF. Cellular debris was removed by centrifugation at 12,500 rpm for 15 minutes at 4°C. The supernatants were transferred to new tubes and supplemented with avidin to a final concentration of 1,000 μg/mL. Samples were incubated for 30 minutes at 4°C with rotation. A 2-mL aliquot of each extract was loaded onto equilibrated Strep-Tactin XT resin, and the pull-down was performed according to the manufacturer’s instructions. Proteins were eluted in 3 fractions of 120, 320 and 160 μL, respectively. The 320-µL fraction which contained most of the eluted proteins was submitted to the Mass Spectrometry Platform (MaSUN) at the University of Namur (UNamur, Belgium) for mass spectrometry analysis.

### Spot dilution assays

Growth and viability of *C. crescentus* strains were assessed by spot dilution assays. For growth assays, overnight cultures were adjusted to an OD_660nm_ of 0.3, and 10-fold serial dilutions (10^-1^ to 10^-7^) were prepared in fresh medium. Five microliters of each dilution were spotted onto PYE agar plates supplemented, when required, with 0.0625 µg/mL rifampicin, 0.125 µg/mL chloramphenicol or 0.5 µg/mL kanamycin.

Plates were incubated at 30°C for 48 hours before imaging. To assess viability during prolonged incubation in stationary phase, overnight cultures were adjusted to an OD_660nm_ of 0.3 and incubated in PYE medium. At 0, 24, 48 and 72 hours, samples were collected and 10-fold serial dilutions were prepared in PYE medium before spotting onto PYE agar plates. Plates were incubated at 30°C for 48 hours before imaging.

### Growth curves

To determine growth kinetics in PYE medium, overnight cultures were adjusted to an OD_660nm_ of 0.06 in fresh PYE medium. Ninety-six-well microplates containing 100 µL of fresh PYE were inoculated with 100 µL of the adjusted bacterial culture (final OD_660nm_ 0.03). Plates were incubated at 30°C with linear shaking in a microplate reader, and OD_660nm_ was measured every 10 minutes for 48 hours. When required, antibiotics were added at twice the final concentration in the 100 µL of fresh PYE medium before inoculation. Data represent the means of three independent experiments and error bars indicate standard deviations.

### RNA-Seq

An eGFP mRNA spike-in was added to each sample immediately before total RNA extraction. The spike-in RNA was generated by *in vitro* transcription from a PCR product using the RiboMAX Large Scale RNA Production System (Promega). The spike-in was added at a final amount of 1 ng per mL of culture at an OD_600nm_ of 0.3. Total RNA was extracted using TRIzol Reagent (Invitrogen) according to the manufacturer’s instructions from two independent biological replicates of *C. crescentus* WT and Δ*rspS* cells. Cells were grown to an OD_660_ nm of 0.3 during exponential phase in the presence or absence of rifampicin (0.125 µg/mL), or to the onset of stationary phase. Extracted RNA samples were treated with TURBO DNase (Invitrogen) according to the manufacturer’s instructions to remove residual DNA. Total RNA was submitted to Sequalis (IPG Group, Belgium) for library preparation and next generation sequencing.

For RNA-Seq analysis, FASTQ reads were aligned using HISAT2 through the Galaxy platform to the *C. crescentus* NA1000 reference genome (NC_011916.1) supplemented with the eGFP spike-in sequence. Gene-associated read counts were generated using featureCounts based on the *C. crescentus* NA1000 reference genome annotation supplemented with the eGFP spike-in entry. For each experimental series, differential gene expression was analyzed using DESeq2. Counts were normalized either using the standard DESeq2 size-factor normalization or using the eGFP spike-in for normalization.

### *In vitro* transcription assay

To study the effect of RspS on multiple-round transcription, the λ phage N25 promoter was used as the transcriptional template. The DNA fragment of this promoter containing a coding region was amplified by PCR and further purified using a Gel Extraction Kit (Omega Bio-Tek). The total reaction mixture was 20 μL. First, *C. crescentus* RNAP holoenzyme (10 nM) was incubated with the DNA template (10 nM) in the transcription buffer at 37 ℃ for 5 min. Second, 1 μL of SEC buffer or RspS (10, 20, 40, 80, and 160 nM) was added to the reaction mixture at 37 ℃ for 5 min. Third, the reaction was started by the addition of an NTP mixture (ATP, UTP, GTP, and CTP, 100 μM each, and 0.03 μM [α-32P]-UTP (45 Bq fmol^−1^), final concentration). The transcription reaction was performed at 37 ℃ for 25 min and stopped by adding 5 μL stop buffer (8 M urea, 20 mM EDTA). The samples were boiled at 95 ℃ for 5 min and then cooled in ice for 2 min. Finally, all the samples were separated on 15% urea-polyacrylamide slab gels (19:1 acrylamide: bis-acrylamide) in TBE buffer and analyzed by Storage Phosphor scanning (Typhoon, GE Healthcare). Raw data were imported into ImageJ for quantification. All values were background-subtracted and then normalized to the value obtained in the absence of RspS to calculate the relative transcriptional activity.

To test the effect of RspS on transcriptional pausing, a DNA template with *his*-pausing site was used in an in vitro transcription assay. RNAP holoenzyme (40 nM) was incubated with linear DNA template (40 nM) at 37 °C to form transcription initiation complexes. Transcription was initiated by addition of a subset of NTPs containing 5 μM UTP, 20 μM ATP, 20 μM GTP, and 0.03 μM [α-^32^P]-UTP (45 Bq fmol^−1^), allowing RNAP to synthesize a 29-nt transcript and stall at the +29G position. Heparin was then added to a final concentration of 50 μg/mL to prevent re-initiation, together with full-length RspS (640 nM) or an equal volume of storage buffer as a control. After incubation at 37 °C for 5 min, transcription was resumed by addition of ATP, UTP, GTP and CTP to final concentrations of 100 μM each. Aliquots were withdrawn at the indicated time points and immediately mixed with stop buffer to terminate transcription. RNA products were resolved on 15% denaturing urea–PAGE and visualized by phosphorimaging using a Typhoon Storage Phosphor Scanner (GE Healthcare).

To study the effect of RspS on the single-round transcription, two canonical promoters (T7 phage T7A1, and *E. coli rrnB P1*) were used as DNA templates. The reaction mixture (20 μL) in transcription buffer containing RNAP core enzyme (80 nM) and a concentration gradient of RspS (0, 80, 320 and 1280 nM) was incubated for 5 min at 37 °C. Then 1 μL σ^70^ (80 nM) and 1 μL promoter DNA (80 nM) were supplemented into the reaction mixture at 37 °C for 5min. The RNA synthesis was initiated by the addition of 1 μL limited NTP mixture (5 μM ATP, 5 μM GTP, 1 μM UTP, and 0.03 μM [α-^32^P]-UTP (45 Bq fmol^−1^).) for 5 min at room temperature to obtain TECs stalled at the template position +29G. The remaining procedure of the assay is the same as above. Raw data were imported into ImageJ for quantification. All values were background-subtracted and then normalized to the value obtained in the absence of RspS to calculate the relative transcriptional activity.

To study whether RspS promotes dissociation of RNAP and RNA from DNA template. Firstly, *C. crescentus* RNAP core enzyme (200 nM, final concentration) was incubated with annealed tDNA-RNA scaffold (200 nM, final concentration, the RNA was labeled with Cy5) in 300 μL transcription buffer (50 mM Tris-HCl, pH 8.0, 50 mM KCl, 5 mM MgCl_2_, 5 mM β-mercaptoethanol) at room temperature for 15 min. Then, ntDNA (2 μM, final concentration, biotin-labeled) was added, and the mixture was incubated at room temperature for 15 min to form a transcription elongation complex. The complex was immobilized on 150 μL Ni-NTA agarose beads (Smart-Lifesciences) pre-washed with transcription buffer. The immobilized complex was washed three times with 400 µL of transcription buffer to remove unbound RNAP and the nucleic acid scaffold. The immobilized complex was eluted with transcription buffer supplemented with 300 mM imidazole. The eluted complex was then immobilized on 200 μL Streptavidin beads (Smart-Lifesciences) pre-washed with transcription buffer. The immobilized complex was washed three times with 400 μL of transcription buffer to remove the incorrectly assembled elongation complex, then resuspended to 220 µL, with a 20 µL sample taken as a control. The resuspended mixture was aliquoted into two tubes (100 μL each). In tube 1, as the control group, 5 μL of transcription buffer was added. In tube 2, 5 μL of RspS (64 μM) was added. The two tubes were incubated at room temperature with shaking for 15 min. Next, 5 μL of NTP mixture (2 mM UTP, GTP, and CTP) was added to the two tubes, respectively, to extend RNA at room temperature with shaking for 5 min. For each tube, 10 μL of the total reaction mixture and 10 µL of the supernatant were taken out and mixed with 5 µL of stop buffer, respectively. The samples were boiled at 95°C for 5min and cooled down on ice for 2 min. Finally, all the samples were separated by 15% urea-polyacrylamide slab gels and analyzed by fluorescein scanning (Typhoon, GE Healthcare). Meanwhile, 10 μL of the total reaction mixture and another 10 µL of supernatant were each mixed with 5 µL of SDS-loading buffer and analyzed by Western blot using an anti-His antibody for RNAP detection.

### Fluorescence-detected DNA release assay

A DNA scaffold with a 5-bp pre-melted bubble mimicking post-termination DNA bubble^39^ was annealed with ntDNA (labeled with Cy5) and tDNA at a 1:1 molar ratio. *C. crescentus* RNAP core enzyme (100 nM) was incubated with the DNA scaffold (200 nM) in 200 μL transcription buffer at 25 ℃ for 15 min. The post-termination complex was immobilized on 200 μL of Ni-NTA agarose beads (Smart Lifesciences) and washed with 500 µL of transcription buffer three times. The mixture was aliquoted into 50 μL portions. The aliquots were supplemented with 10 μL buffer, BSA (10 μM), and RspS (10 µM), respectively, and incubated at room temperature with shaking for 30 min. Subsequently, 10 μL of the total solution and another 10 µL of the supernatant after the beads had precipitated were taken from each aliquot and mixed with 5 µL of stop buffer. All samples were separated by 15% urea-polyacrylamide slab gels and analyzed by fluorescein scanning (Typhoon, GE Healthcare).

### Cryo-EM sample preparation

The RspS-RNAP complex was freshly prepared as described above and mixed with CHAPSO (Hampton Research, Inc.; final concentration 8 mM) prior to grid preparation. About 3 μL of RspS-RNAP complex (40 µM) was applied onto the glow-discharged C-flat CF-1.2/1.3 400 mesh holey carbon grids (Electron Microscopy Sciences) in the chamber of a Vitrobot Mark IV (FEI; 95% chamber humidity at 9.5°C). The grids were subsequently plunge-frozen in liquid ethane.

### Cryo-EM data collection and processing

The micrographs were collected using SerialEM on a 300 keV Titan Krios (FEI) equipped with a Gatan K3 direct electron detector (pixel size 1.087 Å/pixel). A total of 2163 images were recorded using the counting mode (exposure, 2.56 s per 32-frame movie; dose rate, 23 electrons/s; defocus, −1.2 to −2.2 μm). Frames from individual movies were aligned using MotionCor2, and CTF estimates were performed using CTFFIND4. A total of 1,357,032 particles were picked by Blob Picker and extracted with a box size of 200 pixels (pixel size 1.087 Å). After 2D classification (N=50), the selected high-quality 2D classes were then further classified by heterogeneous refinement (N=4). The best class, containing 304,008 particles, was further classified by 3D classification (N=3) using a mask of the βlobe domain of RNAP. The two classes (196,244 particles) that contain the signal of the RspS-LID were refined by nonuniform refinement and local refinement, resulting in a nominal resolution of 3.75 Å at a 0.143 cutoff.

## ACKNOWLEDGEMENTS

This work was supported by the National Natural Science Foundation of China (Grant No. 32200060 to X.X.W. and 32425006 to Y.Z.) and by the Fonds de la Recherche Scientifique F.R.S.—FNRS (Grant No. MIS F.4516.19F, WELBIO-CR-2019S-05 to R.H.). We thank the staff at beamline BL19U at the National Center for Protein Science Shanghai (NCPSS) and at beamline BL02U1 at the SSRF (Shanghai Synchrotron Radiation Facility), Shanghai Advanced Research Institute, Chinese Academy of Sciences, for providing technical support for X-ray diffraction data collection and analysis. We thank the Cryo-EM Facility of Westlake University for support with cryo-EM data collection. We also thank the Mass Spectrometry Facility (MaSUN) at the University of Namur (UNamur, Belgium) for protein digestion and identification by mass spectrometry analysis. L.L. is a Postdoctoral Researcher (CR), and R.H. is a Senior Research Associate (MR) of the F.R.S.—FNRS. We thank Prof. Michael T. Laub at MIT for a valuable discussion and early function exploration of RspS.

## AUTHOR CONTRIBUTIONS

C.Z.Y. performed protein expression and purification, yeast two-hybrid assays, *in vitro* transcription assays, fluorescence polarization assays, and X-ray crystallography and cryo-EM structure determination. L.L. constructed the mutants, performed and analyzed ChIP-Seq, RNA-Seq, and pull-down experiments, survival assays, and growth curves. Y.X.Z. performed the yeast two-hybrid, *in vitro* transcription, and fluorescence polarization assays. X.X.W. discovered RspS, provided evidence for the interaction between RspS and RNAP, and assisted with X-ray crystallography and cryo-EM structure determination. J.C. and G.A. assisted with ChIP-Seq and pull-down experiments, survival assays, and growth curves. C.Y., L.L., M.G., R.H., and Y.Z. conceived and designed the experiments. R.H. and Y.Z. supervised the project. C.Z.Y., Y.X.Z., L.L., R.H. and Y.Z. wrote the manuscript.

## DATA AVAILABILITY

The crystal and cryo-EM data have been deposited in the Protein Data Bank and Electron Microscopy Data Bank. The coordinates and structure factors for RspS(LID)-βlobe and RspS-RNAP are under the accession numbers 44TF and 44TI, respectively. The cryo-EM map for RspS-RNAP is under the accession number EMD-82907. ChIP-Seq and RNA-Seq data have been deposited to the Gene Expression Omnibus (GEO) repository with the accession numbers [GSE348816].

