## supplementary materials for "A novel RNA polymerase-sequestering protein upholds stress adaptation in α-proteobacteria"

### SUPPLEMENTAL MATERIALS

**Extended Table 1. Liquid chromatography-tandem mass spectrometry (LC-MS) analysis of RspS**

| Peptide sequence | Number of amino acids | Charge state | Miss cleavage | Identified number | Score |
| --- | --- | --- | --- | --- | --- |
| K.CGEQFDPEEALK.S | 12 | +2 | 0 | 2 | 75.84 |
| M.ANPDLGAK.Q | 8 | +2 | 0 | 2 | 66.05 |
| R.AVTPDYDADDEK.E | 12 | +2 | 0 | 1 | 38.73 |
| R.AVTPDYDADDEKEAVAPK.E | 18 | +3 | 1 | 4 | 186.71 |
| R.RPAVCPK.C | 7 | +2 | 0 | 3 | 69.39 |

**Extended Table 2. The statistics of the cryo-EM structure of the RspS-RNAP complex**

| | **RspS-RNAP** |
| --- | --- |
| **Data collection** | |
| Number of grids used | 1 |
| Grid type | Holey carbon |
| Microscope/detector | Titan Krios/Gatan K3 direct electron detector |
| Voltage(keV) | 300 |
| Dose rate(e/s) | 23 |
| Pixel size(Å/pix) | 1.087 |
| Total dose(e/$Å^2$) | 50 |
| Total exposure time(s) | 2.56 |
| Number of frames/movies | 32 |
| Defocus range (μm) | -1.2 to -2.2 |
| Number of micrographs | 2163 |
| Particles used for final map | 196,244 |
| Model composition | |
| Non-hydrogen atoms | 24018 |
| Protein residues | 3305 |
| Nucleotide | N/A |
| Ligands ($Zn^{2+}$/$Mg^{2+}$) | 2/1 |
| **Refinement** | |
| Resolution (Å) | 3.74 |
| Map sharpening B factors ($Å^2$) | -170 |
| Clash score | 6.83 |
| Average B factor ($Å^2$) | |
| Protein | 90.8 |
| Nucleotide | N/A |
| Ligand | 88.93 |
| R.m.s deviations | |
| Bond lengths (Å) | 0.002 |
| Bond angles (°) | 0.461 |
| Ramachandran plot | |
| Favored (%) | 98.11 |
| Allowed (%) | 1.89 |
| Outliers (%) | 0 |

**Extended Table 3. The statistics of the crystal structure of RspS(LID)-βlobe complex**

| | RspS(LID)-βlobe |
| --- | --- |
| **Data collection** | |
| Space group | $P\ 1\ 2_1\ 1$ |
| Cell dimensions | |
| a, b, c (Å) | 54.51, 64.89, 121.62 |
| A, β, γ (°) | 90, 93.35, 90 |
| Resolution (Å) | 48.60-2.20 |
| Rsym or Rmerge | 0.079 (0.75) |
| I/σI | 18.8 (1.2) |
| Completeness (%) | 96.8 (74.7) |
| Redundancy | 4.9 (2.7) |
| $CC_{1/2}$ in highest shell | 0.668 |
| Refinement | |
| Resolution (Å) | 48.60-2.20 |
| No. reflections | 35782 |
| Rwork/ Rfree | 0.1924/0.2500 |
| No. of atoms | |
| Protein | 5149 |
| Ligand/ion | 3/2 |
| Water | 235 |
| B-factors ($Å^2$) | |
| Protein | 39.11 |
| Ligand/ion | 46 |
| Water | 36.57 |
| R.m.s deviations | |
| Bond lengths (Å) | 0.01 |
| Bond angles (°) | 1.13 |
| Ramachandran plot | |
| Favored (%) | 95.8 |
| Allowed (%) | 4.2 |
| Disallowed (%) | 0 |

Numbers in parenthesis are for highest resolution.

**Extended Table 4. Strains used in this study**

| Strains | Sources |
| --- | --- |
| *C. crescentus* | |
| NA1000 (WT laboratory strain derived from CB15) | [1] |
| NA1000 Δ*rspS* | This study |
| NA1000 $rspS^{K9E}$ | This study |
| NA1000 $rspS^{K18E}$ | This study |
| NA1000 $rspS^{K31E}$ | This study |
| NA1000 *rspS-Twin-Strep* | This study |
| NA1000 $rspS^{K9E}$*-Twin-Strep* | This study |
| *E. coli* | |
| Top10 | Life Technologies |
| MT607 (carries pRK600 plasmid) | [2] |
| DH10B (carries pMR10 plasmid) | M. R. K. Alley, unpublished |

**Extended Table 5. Plasmids and constructs used in this study.**

| REAGENT or RESOURCE | source |
| --- | --- |
| **Plasmids** | |
| pET28a-CcRspS(FL) | This study |
| pET28a-CcRspS(aa1-38) | This study |
| pET28a-CcRspS(aa1-53) | This study |
| pET28a-CcRspS(aa1-89) | This study |
| pET28a-CcRspS(aa39-156) | This study |
| pET28a-CcRspS(FL)-M1C | This study |
| pET28a-TEV-CcRspS(FL)-strepII | This study |
| pET28a-TEV-eGFP-strepII | This study |
| pGADT7-CcRspS(FL) | This study |
| pGBKT7-CcrpoA | This study |
| pGBKT7-CcrpoB | This study |
| pGBKT7-CcrpoC | This study |
| pGBKT7-CcrpoD | This study |
| pGBKT7-CcrpoZ | This study |
| pGBKT7-CcrpoB_R1 | This study |
| pGBKT7-CcrpoB_R2 | This study |
| pGBKT7-CcrpoB_R3 | This study |
| pGBKT7-CcrpoB_R4 | This study |
| pGBKT7-CcrpoB_R5 | This study |
| pGBKT7-CcrpoB_R6 | This study |
| pGBKT7-CcrpoB_β1 | This study |
| pGBKT7-CcrpoB_β1-βlobe | This study |
| pGBKT7-CcrpoB_βlobe | This study |
| pGADT7-CcRspS_R1 | This study |
| pGADT7-CcRspS_R2 | This study |
| pGADT7-CcRspS_R3 | This study |
| pGADT7-CcRspS_R4 | This study |
| pET28a-TEV-CcrpoB_βlobe | This study |
| pGADT7-CcRspS(L6A) | This study |
| pGADT7-CcRspS(K9A) | This study |
| pGADT7-CcRspS(I11A) | This study |
| pGADT7-CcRspS(C12A) | This study |
| pGADT7-CcRspS(C15A) | This study |
| pGADT7-CcRspS(F19A) | This study |
| pGADT7-CcRspS(Y20A) | This study |
| pGADT7-CcRspS(D21A) | This study |
| pGADT7-CcRspS(L22A) | This study |

| | |
| --- | --- |
| pGADT7-CcRspS(N23A) | This study |
| pGADT7-CcRspS(C29A) | This study |
| pGADT7-CcRspS(K31A) | This study |
| pGADT7-CcRspS(C32A) | This study |
| pGADT7-CcRspS(K9E) | This study |
| pGADT7-CcRspS(K18E) | This study |
| pGADT7-CcRspS(K31E) | This study |
| pGBKT7-CcrpoB_βlobe (D308A) | This study |
| pGBKT7-CcrpoB_βlobe (V310A) | This study |
| pGBKT7-CcrpoB_βlobe (M312A) | This study |
| pGBKT7-CcrpoB_βlobe (G315R) | This study |
| pGBKT7-CcrpoB_βlobe (E316A) | This study |
| pGBKT7-CcrpoB_βlobe (I317A) | This study |
| pGBKT7-CcrpoB_βlobe (E320A) | This study |
| pGBKT7-CcrpoB_βlobe (A365R) | This study |
| pGBKT7-CcrpoB_βlobe (I366A) | This study |
| pACYC-Cc-*rpoA-rpoZ* | (Wu et al., 2023) |
| pCOLA-Cc-*rpoB-rpoC* | (Wu et al., 2023) |
| pET28b-*rpoD* | (Wu et al., 2018) |
| pARTaq-N25-$\lambda t_{R2}$ | Lab collection |
| pARTaq-N25 | Lab collection |
| T-EcrrnB-P1 | Lab collection |
| T-T7A1 | Lab collection |
| T-N25-Hispause-$\lambda t_{R2}$ | (You et al., 2019) |
| pARTaq-N25-mangoIII-$\lambda t_{R2}$ | This study |
| pNPTS138 | M. R. K. Alley, unpublished |
| pNPTS138-Δ*rspS* | This study |
| pNPTS138-$rspS^{K9E}$ | This study |
| pMCS-1-*Twin-Strep*_3' | Lab collection |
| pNPTS138-*rspS-Twin-Strep* | This study |
| pMR10 | R. Roberts and C. Mohr, unpublished |
| pMR10-$P_{rspS}$-*rspS* | This study |
| pMR10-$P_{rspS}$-$rspS^{\Delta LID}$ | This study |
| pMR10-$P_{rspS}$-$rspS^{\Delta LR-EFD}$ | This study |

### SUPPLEMENTAL FIGURES

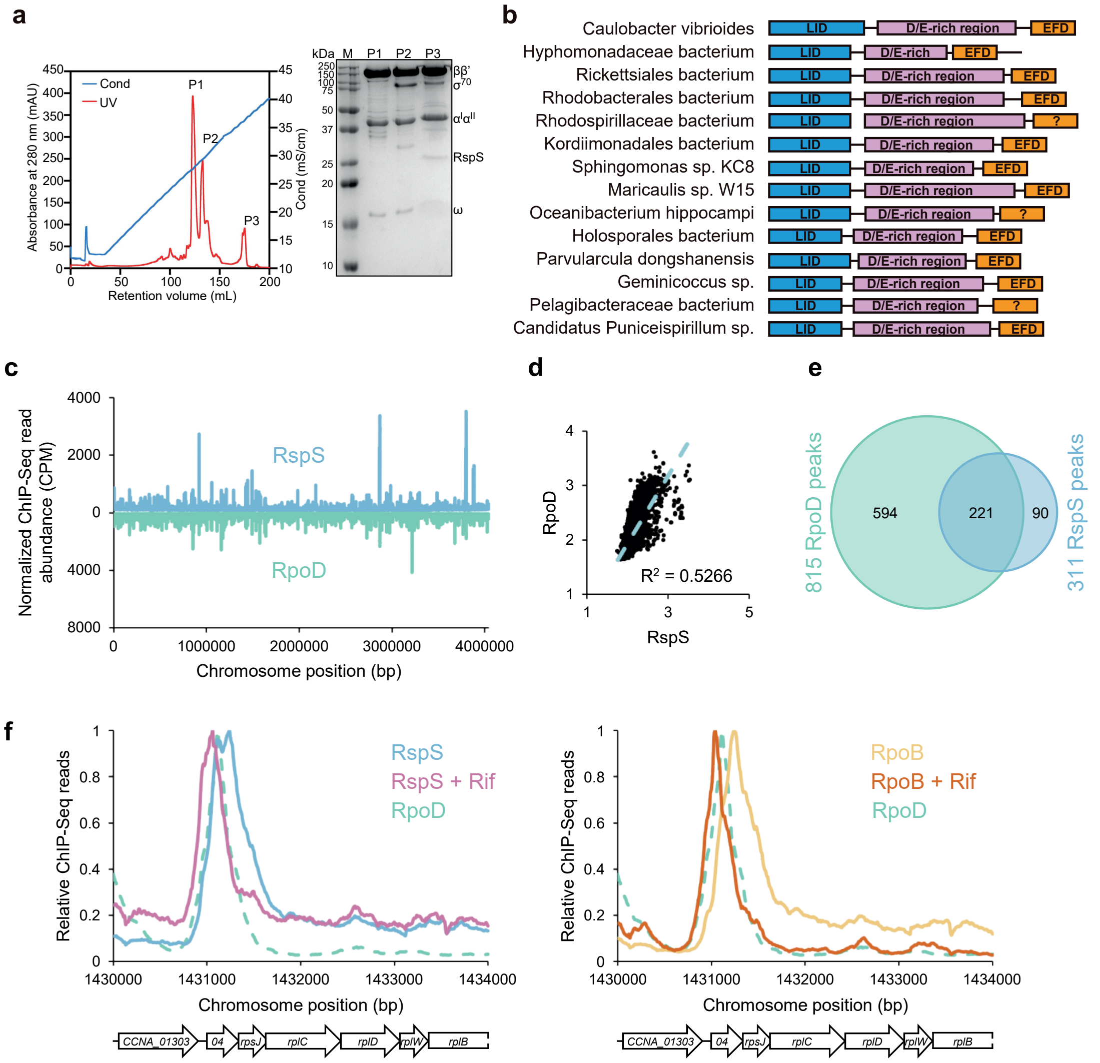


**Extended Data Figure 1. The identification of RspS as an RNAP-associated factor. a,** RspS consistently co-elutes with RNAP during endogenous purification of *C. crescentus* RNAP from an anion exchange chromatography column. **b,** Within the phylum *Alphaproteobacteria*, RspS contains a highly conserved LID domain, a less conserved EFD domain, and a D/E-rich middle linker (sequences with more than 25% of the amino acid residues being D or E were annotated as containing a D/E-rich region. The conservation of the LID was determined based on structural and sequence alignments, whereas the conservation of the EFD was assessed based on sequence alignments. In RspS proteins from *Rhodospirillaceae*, *Oceanibacterium*, and *Pelagibacteraceae*, no sequence conservation was observed in the C-terminal region). **c,** Genome-wide ChIP-Seq occupancy profiles of RspS (top) and RpoD (bottom) in NA1000 *RspS-Twin-Strep* cells grown in PYE medium. ChIP-Seq signal is shown as normalized read abundance in counts per million (CPM). The genome was divided into 500 bp bins, and for each bin, the overlapping number of reads was reported as a function of the total number of mapped reads (in millions). **d,** Correlation between RspS and RpoD ChIP-Seq signals per 500-bp genomic bin. Each point represents one genomic bin. **e,** Overlap between significant RspS and RpoD ChIP-Seq peaks (fold enrichment > 2). **f,** Representative ChIP-Seq occupancy profiles of RpoD, RspS and RpoB at the ribosomal operon in NA1000 *RspS-Twin-Strep* cells grown in the absence or presence of rifampicin (Rif). RpoD (dashed green), RspS (blue), RspS + Rif (purple), RpoB (yellow), and RpoB + Rif (orange) ChIP-Seq profiles are shown. Coding sequences are indicated below the profiles. ChIP-Seq signals were normalized to the maximum signal within the displayed genomic region (positions 1,430,000–1,434,000) and are shown in 10-bp bins.

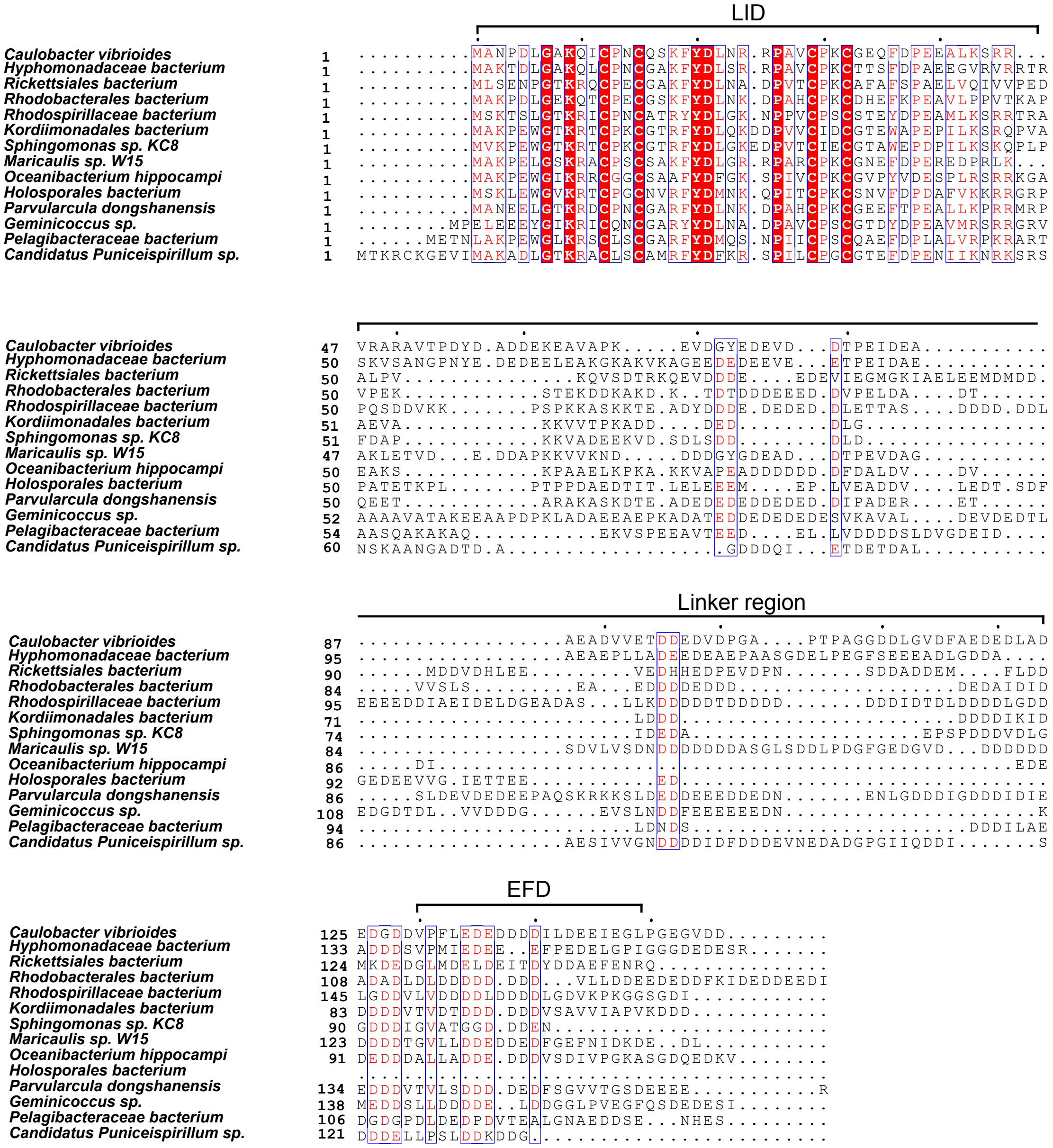


**Extended Data Figure 2. The sequences alignment of representative RspS encoded in *alphaproteobacteria*.**

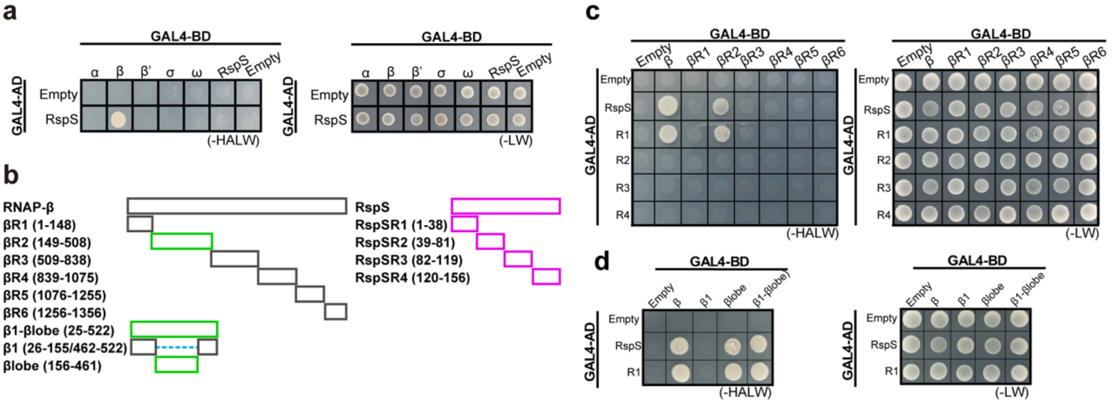


**Extended Data Figure 3. Validation of the interaction between RNAP and RspS. a,** RspS interacts with the RNAP-β subunit. **b,** Constructs used for the yeast two-hybrid assays for **c** and **d**. **c,** The RspS-LID interacts with RNAP-βR2 (residues 149-508). **d,** The RspS-LID interacts with RNAP-βlobe.

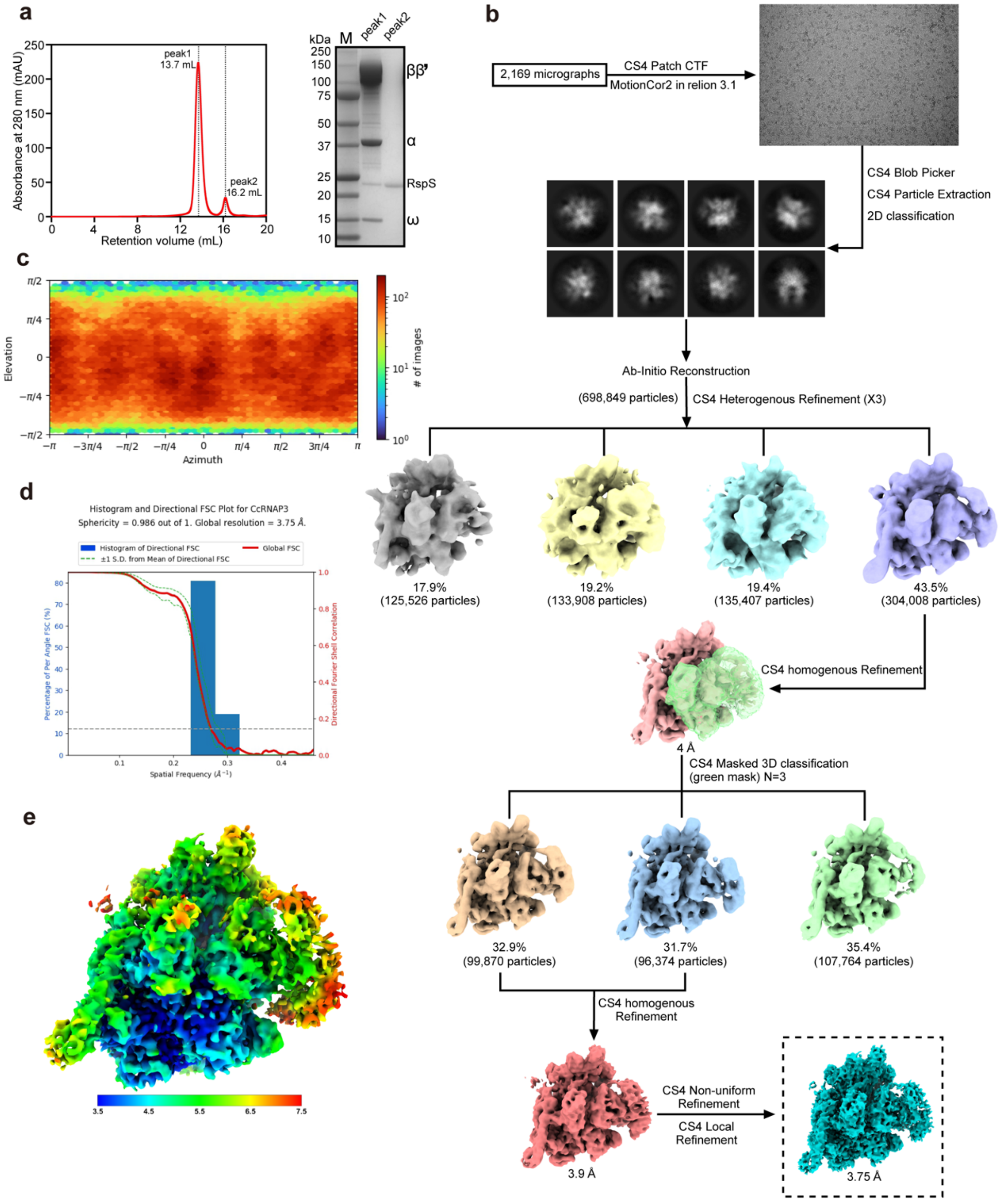



**Extended Data Figure 4. The complex assembly and processing pipeline for cryo-EM map construction of the RspS-RNAP complex. a,** Elution peaks of RspS-RNAP from a size-exclusion column and the SDS-PAGE of the elution peaks. **b,** The flowchart of the data processing of the RspS-RNAP complex. **c,** Euler angle distribution of the RspS-RNAP complex in the final cryoSPARC 3D reconstruction. **d,** The 3D FSC plot. The dotted line represents a 0.143 cutoff of the global FSC curve. **e,** The map is colored by local resolution.

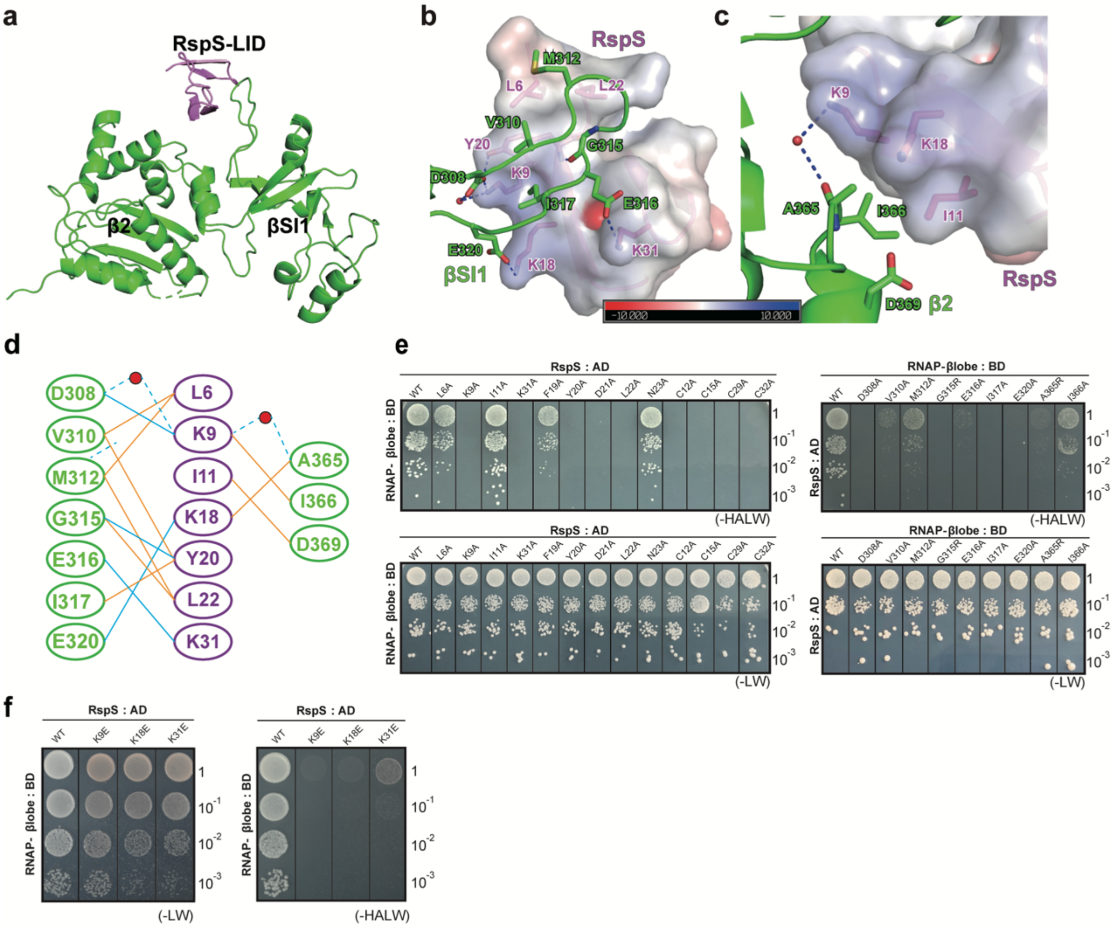


**Extended Data Figure 5. The validation of the interface between RspS-LID and RNAP-lobe domain.** **a,** Crystal structure of the RspS-LID in complex with the RNAP-lobe domain. **b,** and **c,** Two interaction interfaces between RspS-LID and the RNAP-lobe domain. **d,** Schematic representation of LID-βSI1 interactions. **e,** The yeast two-hybrid experiments show that mutations in the interface residues disrupt the interaction between RspS-LID and the RNAP lobe domain. **f,** The yeast two-hybrid experiments show that mutations in the three polar residues disrupt the interaction between RspS-LID and the RNAP lobe domain

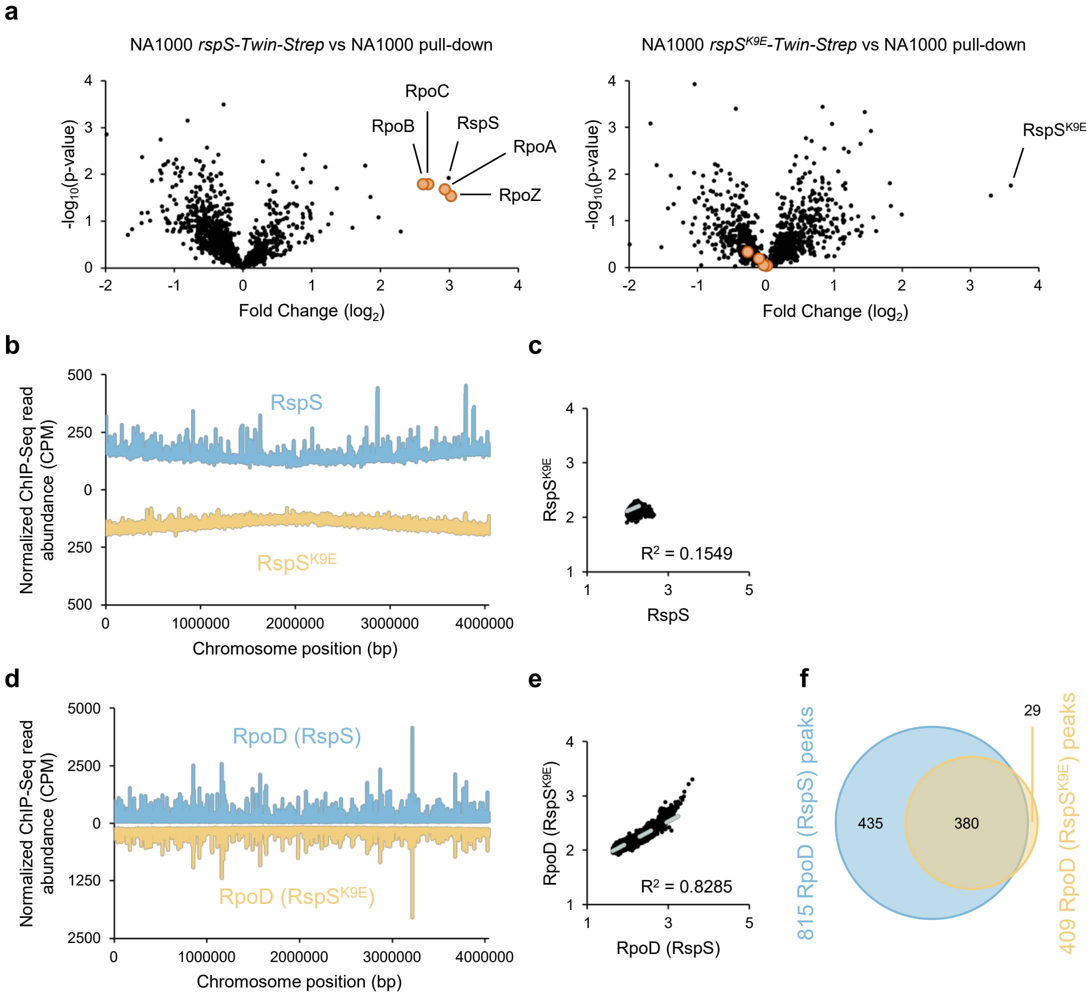


**Extended Data Figure 6. RspS interacts with genomic DNA through its interaction with RNAP.** **a,** Volcano plots showing proteins enriched following affinity purification of RspS-Twin-Strep (left) or RspS$^{K9E}$-Twin-Strep (right) from *C. crescentus* NA1000 *rspS-Twin-Strep* or NA1000 *rspS*$^{K9E}$*-Twin-Strep* relative to an untagged NA1000 control. **b,** Genome-wide ChIP-Seq occupancy profiles of RspS (top) and RspS$^{K9E}$ (bottom) in NA1000 *rspS-Twin-Strep* and NA1000 *rspS*$^{K9E}$*-Twin-Strep* cells grown in PYE medium. ChIP-Seq signals are shown as normalized read abundance in counts per million (CPM). The genome was divided into 500 bp bins, and for each bin, the overlapping number of reads was reported as a function of the total number of mapped reads (in millions). **c,** Correlation between RspS and RspS$^{K9E}$ ChIP-Seq signals per 500-bp genomic bin. Each point represents one 500-bp genomic bin. **d,** Genome-wide ChIP-Seq occupancy profiles of RpoD in NA1000 *rspS-Twin-Strep* (top) and NA1000 *rspS*$^{K9E}$*-Twin-Strep* (bottom) cells grown in PYE medium. ChIP-Seq signals are shown as normalized read abundance in counts per million (CPM). The genome was divided into 500 bp bins, and for each bin, the overlapping number of reads was reported as a function of the total number of mapped reads (in millions). **e,** Correlation between RpoD ChIP-Seq signals obtained from NA1000 *rspS-Twin-Strep* and NA1000 *rspS*$^{K9E}$*-Twin-Strep* cells. **f,** Overlap between significant RpoD ChIP-Seq peaks identified in NA1000 *rspS-Twin-Strep* and NA1000 *rspS*$^{K9E}$*-Twin-Strep* cells (fold enrichment > 2).

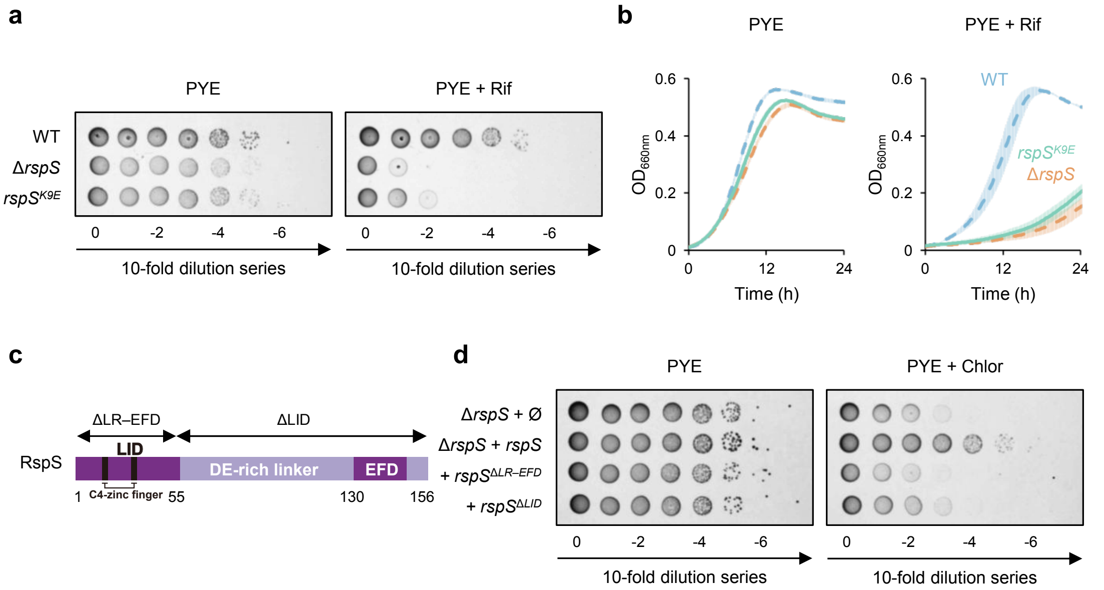


**Extended Data Figure 7. Deletion of *rspS* increases rifamycin susceptibility.** **a,** Serial dilution spot assays of the WT strain, the Δ*rspS* and the $rspS^{K9E}$ mutant grown on PYE agar plates in the absence or presence of rifampicin (Rif; 0.625 μg/mL). **b,** Growth curves of the WT strain, the Δ*rspS* and the $rspS^{K9E}$ mutant grown in PYE medium in the absence or presence of rifampicin (0.125 μg/mL). **c,** Schematic representation of RspS showing the truncated variants expressed in the Δ*rspS* mutant shown in panels **d**. **d,** Serial dilution spot assays of the Δ*rspS* mutant carrying an empty plasmid (pMR10-Ø), or a plasmid expressing full-length or a truncated variant of *rspS* from its own promoter (pMR10-$P_{rspS}$-*rspS*, pMR10-$P_{rspS}$-$rspS^{ΔLR–EFD}$ or pMR10-$P_{rspS}$-$rspS^{ΔLID}$) grown on PYE agar plates in the absence or presence of chloramphenicol (Cam; 0.125 μg/mL).

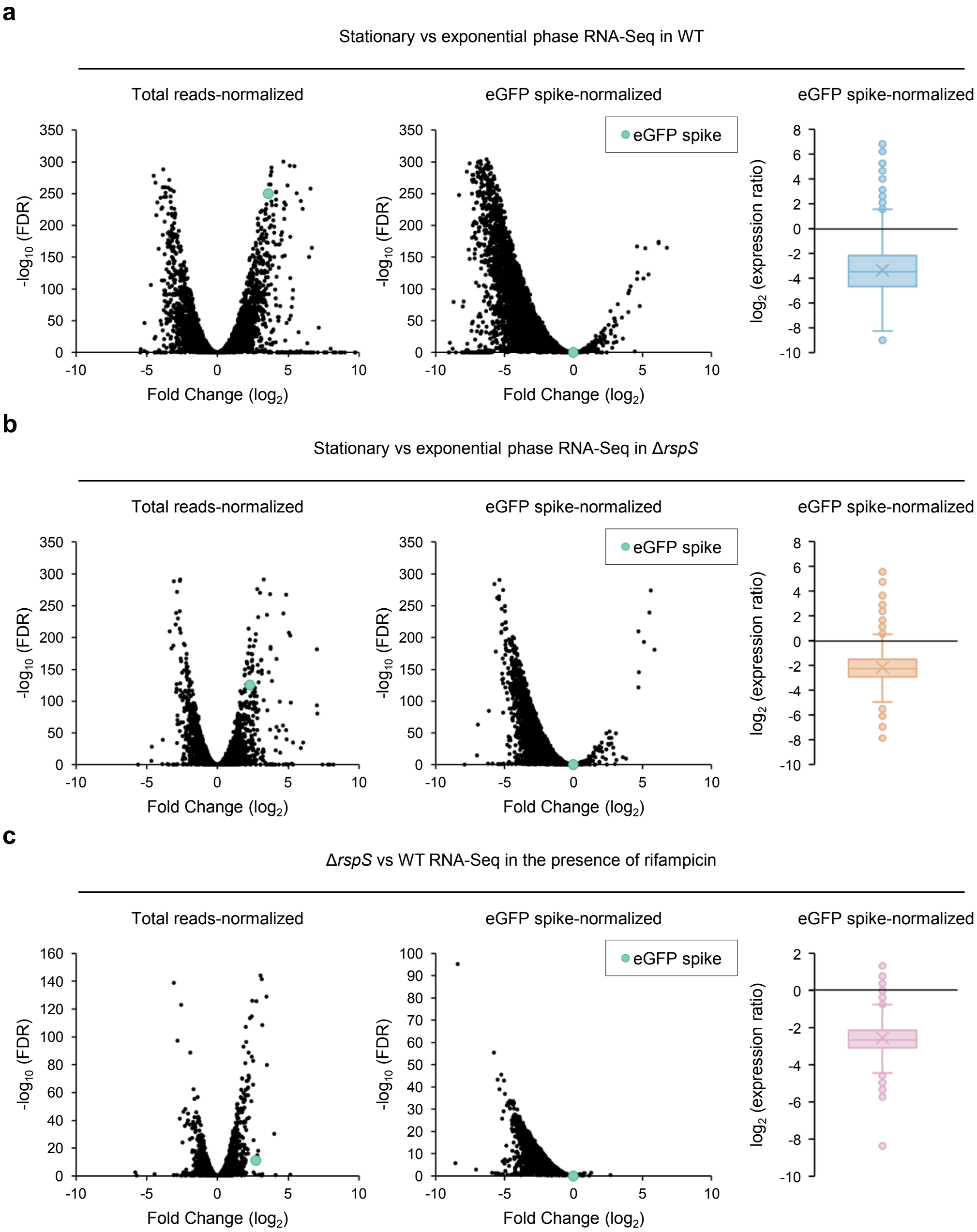



**Extended Data Figure 8. Validation of eGFP spike-in normalization using rifampicin-treated Δ*rspS* cells.** **a,** Transcriptomic comparison of stationary-phase and exponential-phase WT cells. The volcano plot on the left shows differential gene expression following standard DESeq2 normalization. The volcano plot in the center shows differential gene expression after normalization to an eGFP mRNA spike-in. The box plot on the right shows the distribution of transcript abundance in stationary-phase WT cells relative to exponentially-phase WT cells after eGFP spike-in normalization. **b,** Transcriptomic comparison of stationary-phase and exponential-phase Δ*rspS* cells. The volcano plot on the left shows differential gene expression following standard DESeq2 normalization. The volcano plot in the center shows differential gene expression after normalization to an eGFP mRNA spike-in. The box plot on the right shows the distribution of transcript abundance in stationary-phase Δ*rspS* cells relative to exponentially-phase Δ*rspS* cells after eGFP spike-in normalization. **c,** Transcriptomic comparison of Δ*rspS* and WT cells grown in the presence of rifampicin (Rif; 0.125 mg/mL). The volcano plot on the left shows differential gene expression following standard DESeq2 normalization. The volcano plot in the center shows differential gene expression after normalization to an eGFP spike-in. The box plot on the right shows the distribution of transcript abundance in $\Delta$*rspS* cells relative to WT cells after eGFP spike-in normalization.

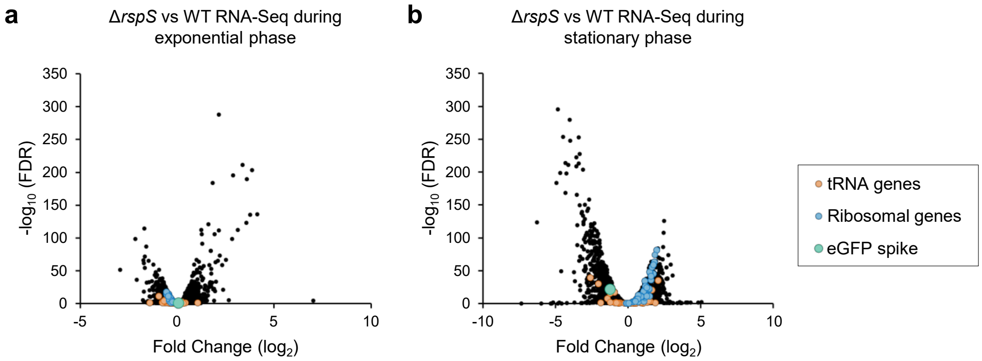


**Extended Data Figure 9. Transcription levels of genes related to translation in $\Delta$*rspS* cells.** Volcano plot showing differential gene expression during exponential (**a**) or stationary (**b**) growth of $\Delta$*rspS* cells relative to the WT strain grown in PYE medium. Ribosomal and tRNA genes are shown in blue and orange, respectively.
